# Limited proteolysis mass spectrometry guides the biochemical interpretation of AI-generated protein conformational ensembles

**DOI:** 10.64898/2026.12.18.775215

**Authors:** Claudio Bassot, Dovydas Januška, Eliška Fürst, Tomas Koudelka, Ilaria Piazza

**Affiliations:** Max-Delbrück-Center for Molecular Medicine in the Helmholtz Association (MDC), Berlin, Germany; Science for Life Laboratory, Department of Molecular Biosciences, The Wenner-Gren Institute, Stockholm University, Stockholm, Sweden; Department of Microbiology, Tumor and Cell Biology, Karolinska Institutet, Solna, Sweden

**Keywords:** LiP-MS, structural proteomics, protein conformations, protein modeling, structural ensemble prediction

## Abstract

Proteins are dynamic molecules whose functions depend on their ability to adopt alternative conformations. While artificial intelligence (AI) is transforming our ability to explore protein conformational landscapes, assigning biochemical meaning to individual conformations remains a fundamental challenge. Here, we show that limited proteolysis coupled with mass spectrometry (LiP-MS) provides experimental signatures that can guide the interpretation of these landscapes. By mapping ATP- and staurosporine-responsive peptides onto experimentally determined structures of 41 proteins, we identified recurring ligand-associated structural trends involving reduced solvent accessibility, increased residue depth and increased local packing. These trends were most apparent in regions covered by fully tryptic LiP-responsive peptides and enabled discrimination of experimental conformational states with 72% accuracy across 25 structural comparisons. Exploiting these structural signatures to rank AI-generated conformations of six proteins, we achieved balanced accuracies of 79% and 85% when prioritizing 20% and 14% of the analyzed models, respectively. Our findings establish a proof of principle for using proteome-scale experimental probing to assign biochemical relevance to AI-generated protein conformations, providing a route toward condition-specific interpretation of protein conformational landscapes.

**Significance Statement:** Artificial intelligence can generate alternative protein conformations, but identifying which conformations are relevant under specific biochemical conditions remains challenging. We show that experimental measurements of protein accessibility obtained through limited proteolysis mass spectrometry can help prioritize these conformations. Our work illustrates how proteome-scale experimental probing can complement computational structural modeling, providing a route toward understanding protein conformational landscapes in their biochemical context.

## Introduction

The interactions between proteins and small-molecule ligands are fundamental to nearly all biological processes: protein function indeed relies on interactions with small molecules, including metabolites, which act as substrates, cofactors, and allosteric regulators. Enzymes, in particular, use small molecules not only for catalysis but also for stabilizing specific structural states that enable or constrain function (Gutteridge & Thornton, 2005). A key aspect of protein–ligand interactions is therefore the conformational rearrangement that accompany ligand binding, which may involve subtle local changes or broader structural reorganization, often extending beyond the immediate binding site through allosteric mechanisms (Gutteridge & Thornton, 2005; Riziotis et al., 2022). Importantly, such effects often arise not from the creation of entirely new structures, but from shifts in the relative populations of pre-existing conformational states (Henzler-Wildman & Kern, 2007). These ensemble-level changes are fundamental to molecular recognition, enzymatic regulation, and signaling, and their perturbation is frequently associated with disease states (Nussinov & Tsai, 2013) but as well specific transient states can themselves be the target of therapeutically relevant ligand (Nussinov & Tsai, 2013).

Multiple experimental approaches are available to study protein conformational dynamics (Henzler-Wildman & Kern, 2007), each offering distinct strengths and limitations. High-resolution techniques such as X-ray crystallography and cryo-electron microscopy can capture multiple conformational states, but rely on the isolation or stabilization of specific structures. Nuclear magnetic resonance spectroscopy provides detailed information on protein dynamics in solution, yet remains restricted to relatively small proteins or domains. Hydrogen–deuterium exchange mass spectrometry reports on solvent exposure and local dynamics of the protein backbone but is experimentally demanding and difficult to scale to large protein sets. Despite the availability of powerful experimental techniques, scalable strategies to identify ligand-specific conformational states across large protein sets remain limited.

An alternative strategy to discriminate alternative protein conformations is based on controlled proteolysis combined with liquid chromatography–mass spectrometry, which enables the proteome-wide quantification of peptide fragments generated under native conditions. Changes in protease accessibility across conditions reflect local exposure, flexibility, and structural stabilization of protein regions, providing a readout of how conformational ensembles respond to perturbations such as ligand binding. This approach, commonly referred to as limited proteolysis–mass spectrometry (LiP-MS) (Schopper et al., 2017; Piazza et al., 2018; Malinovska et al., 2022), does not yield atomic-resolution structures, but captures condition-dependent conformational signatures that report on shifts in the relative populations of structural states.

Computational approaches offer powerful means to explore protein conformational dynamics, yet they face important limitations when applied to ligand-dependent state identification (Abramson et al., 2024; Nussinov & Tsai, 2013). Molecular dynamics simulations can, in principle, capture conformational transitions at atomic resolution, but remain computationally demanding and difficult to scale beyond individual systems or long timescales. Deep learning–based structure prediction methods, most notably AlphaFold2 (Jumper et al., 2021), have revolutionized static structure prediction, but are not designed to identify which conformational state is adopted under a specific biochemical condition (a limitation that persists as well in AlphaFold3 (Follonier et al., 2026)).

While subsampling strategies (Del Alamo et al., 2022) and ensemble-generation methods can produce multiple plausible conformations, these models represent structural hypotheses rather than experimentally validated states, and the generative models themselves provide no criterion to determine which conformation corresponds to a ligand-bound or apo ensemble. More recent approaches explicitly designed to generate conformational ensembles, including AFsample2 (Kalakoti & Wallner, 2025), Cfold (Bryant & Noé, 2024), and BioEmu (Lewis et al., 2025), expand the accessible structural space but similarly require external information to annotate and rank models in a condition-specific manner.

Mass spectrometry–based structural data of different kind have been used to annotate ensembles in other settings. For Hydrogen–deuterium exchange mass spectrometry, maximum-entropy reweighting of simulated ensembles recovered correctly weighted populations in benchmarks with synthetic target data, even when the relevant conformations were rarely sampled (Bradshaw et al., 2020). For AlphaFold2 ensembles, crosslinks and monolinks from cross-linking mass spectrometry (XL-MS) were used to select the open or closed conformation of three proteins, with scoring functions based on residue depth from the protein surface (Manalastas-Cantos et al., 2024). LiP-MS differs in two respects: proteinase K cleaves with little sequence specificity under native conditions, so accessibility is probed along the whole sequence rather than mainly at lysine residues, and the experiment is performed in complex lysates across a ligand titration, which gives dose-dependent, peptide-level responses for many proteins in parallel.

As computational approaches expand the range of protein conformations that can be generated, an increasingly important challenge is to determine which of these conformations are most consistent with a given biochemical condition. As a result, despite substantial progress in computational modeling, identifying ligand-specific conformational states remains an open challenge without experimental evidence capable of distinguishing between alternative conformations.

To address these limitations, we present an integrated experimental–computational strategy to identify ligand-specific conformational states from protein structural ensembles. Our approach leverages LiP-MS as a proteome-scale experimental readout of conformational accessibility and stabilization and uses this information to annotate ensembles of protein models generated by modern structure prediction methods. Rather than attempting to predict structures *de novo* or impose explicit geometric restraints, we use LiP-derived structural signatures to classify and rank conformations according to their consistency with ligand-bound or apo-like states. As a proof of principle, we apply this framework to two LiP datasets probing ATP- and staurosporine-binding proteins and benchmark the results against experimentally determined apo and ligand-bound structures deposited in the Protein Data Bank (Berman et al., 2000).

Together, this work establishes a proof of principle framework for using proteome-scale conformational probing to annotate ligand-specific structural states within computationally generated ensembles, while explicitly acknowledging the current limitations in sampling and structural resolution.

## Results

### Structural characterization of LiP-responsive protein regions

We applied limited proteolysis coupled with mass spectrometry (LiP-MS) to probe ligand-induced conformational changes in proteins responding to ATP and staurosporine (**Figure 1A**). Cell lysates were incubated with increasing concentrations of either ligand and subjected to two sequential stages of proteolysis serving different purposes. First, proteins were subjected to limited proteolysis under native conditions using proteinase K (PK), a broadly specific protease that preferentially cleaves solvent-exposed or conformationally accessible protein regions. Ligand-induced changes in protein conformation can alter local susceptibility to proteolysis, generating condition-dependent cleavage patterns. Following limited proteolysis, proteins were denatured and subjected to complete digestion with trypsin to generate peptides of suitable size and physicochemical properties for liquid chromatography–mass spectrometry (LC-MS) analysis. Unlike the preceding PK digestion, this second proteolytic step serves an analytical purpose and does not itself probe native protein structure.

**Figure 1:**
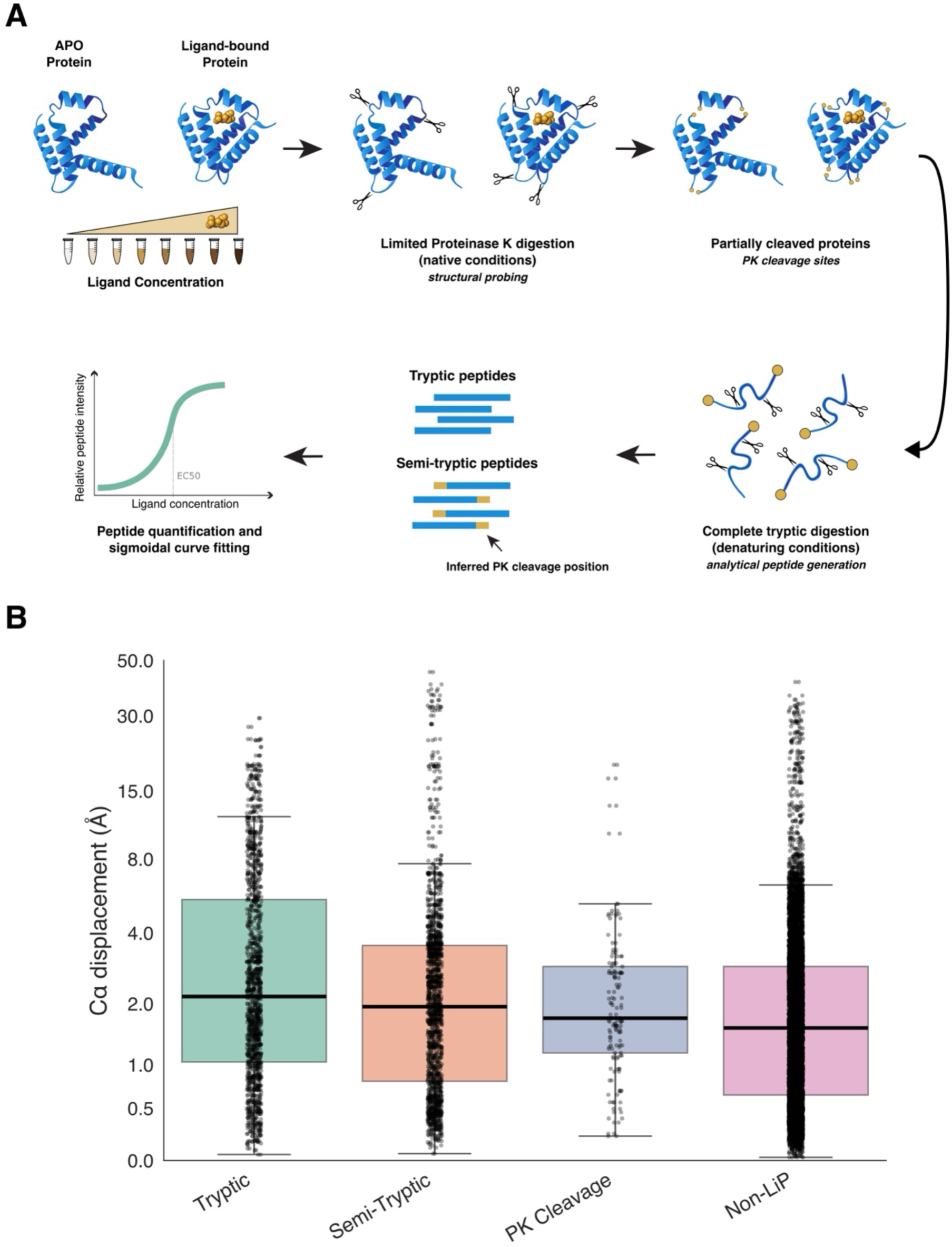
LiP-MS experimental workflow and structural characterization of LiP-derived accessibility signatures. A) Schematic representation of the LiP-MS experimental workflow. Cell lysates are incubated with increasing concentrations of ligand and subjected to limited proteolysis with proteinase K (PK) under native conditions to probe ligand-dependent changes in proteolytic susceptibility. Following limited proteolysis, proteins are denatured and completely digested with trypsin to generate peptides suitable for LC-MS analysis. Fully tryptic peptides are bounded by two tryptic cleavage sites, whereas semi-tryptic peptides contain one tryptic terminus and one non-tryptic terminus generated during the preceding PK digestion. The latter identifies the inferred PK cleavage position (highlighted in yellow). Peptide abundances are quantified by LC-MS across the ligand concentration series and fitted to sigmoidal dose–response curves to identify LiP-responsive peptides. LiP-peptides are filtered by their Pearson correlation coefficient r. B) Distribution of Cα displacement between ligand-bound and reference conformations for residues associated with different LiP-derived structural readouts. Cα displacement was calculated as the distance between corresponding Cα atoms following global structural superimposition and is expressed in Å. Structural readouts comprise residues covered by fully tryptic LiP-responsive peptides (green; 58 peptides), residues covered by semi-tryptic LiP-responsive peptides (salmon; 78 peptides), individual PK cleavage positions inferred from semi-tryptic peptides (blue-grey; 69 positions), and residues covered by non-LiP peptides (pink; 374 peptides). Boxes represent the interquartile range (IQR; 25th–75th percentile), horizontal lines indicate the median, and whiskers extend to the most extreme values within 1.5 times the IQR. Individual residue-level values are overlaid. The y-axis uses an inverse hyperbolic sine (asinh) scale to accommodate the wide dynamic range of the data.

The resulting peptides can be distinguished according to their proteolytic termini (**Figure 1A**). Fully tryptic peptides have both termini consistent with tryptic specificity, and changes in their abundance indirectly report changes in susceptibility to PK cleavage within the corresponding protein regions. Semi-tryptic peptides contain one tryptic terminus and one non-tryptic terminus attributed to the preceding PK digestion. The latter therefore allows us to infer the position of a structurally informative PK cleavage event.

LiP-responsive peptides were identified by monitoring dose-dependent changes in peptide abundance across the ligand concentration series and fitting the resulting profiles to sigmoidal dose–response curves (r ≥ 0.75; see Methods). For the subsequent structural analyses, we considered the residues covered by fully tryptic and semi-tryptic LiP-responsive peptides. For semi-tryptic peptides, we additionally analyzed the individual residue positions corresponding to their inferred PK cleavage sites, allowing us to examine structural changes specifically at the sites of proteolysis rather than across the entire peptide region. These cleavage positions thus represent residue-level structural features derived from semi-tryptic peptides, rather than independent experimental measurements. Quantified peptides that did not exhibit sigmoidal dose–response behavior (non-LiP peptides) served as an internal reference..

To investigate whether LiP-derived accessibility signatures map to protein regions undergoing ligand-induced conformational rearrangements, we assembled a structural benchmark dataset comprising 34 proteins with available apo and nucleotide-bound structures from the ATP dataset and eight kinases with available active and staurosporine-bound structures from the staurosporine dataset, yielding 41 unique proteins and 42 protein–ligand comparisons (see Methods and **Supplementary Table 1**). Throughout this study, we refer to the structures used for comparison with the ligand-bound states as reference conformations.

Following global structural superimposition, we calculated the distance between the corresponding alpha-carbon (Cα) atoms of each residue in the two structures (hereafter referred to as Cα displacement; see Methods). This metric quantifies the extent to which individual residues change their spatial position relative to the overall protein structure. Residues covered by fully tryptic LiP-responsive peptides showed a distribution shifted toward larger Cα displacement values compared with the other structural readouts (**Figure 1B**), suggesting that changes in the abundance of these peptides preferentially report on protein regions undergoing conformational rearrangements. Residues covered by semi-tryptic LiP-responsive peptides exhibited a smaller shift relative to non-LiP residues, whereas the distribution of Cα displacement values at inferred PK cleavage positions was more similar to that of non-LiP residues.

### Ligand-dependent changes in the local structural environment of LiP-responsive regions

Although Cα displacement captures the extent of residue repositioning between conformational states, it does not directly describe changes in the local structural environment that may influence susceptibility to proteolysis. To investigate the structural basis of LiP-derived accessibility signatures, we mapped LiP-responsive peptides and their associated PK cleavage positions onto experimental protein structures (**Figure 2A**) and considered three complementary residue-level structural descriptors (**Figure 2B**): i) *relative solvent accessibility* (RSA), which quantifies the solvent-exposed surface area of a residue relative to its maximum possible exposure; ii) *residue depth*, which describes the distance of a residue from the protein surface; and iii) *contact number*, which quantifies the number of neighbouring residues within a defined distance and reflects local packing. Together, these descriptors characterize different aspects of the local structural environment that may influence proteolytic susceptibility. All descriptors were calculated for individual protein chains, excluding bound ligands and other chains within biological assemblies (see Methods).

**Figure 2.**
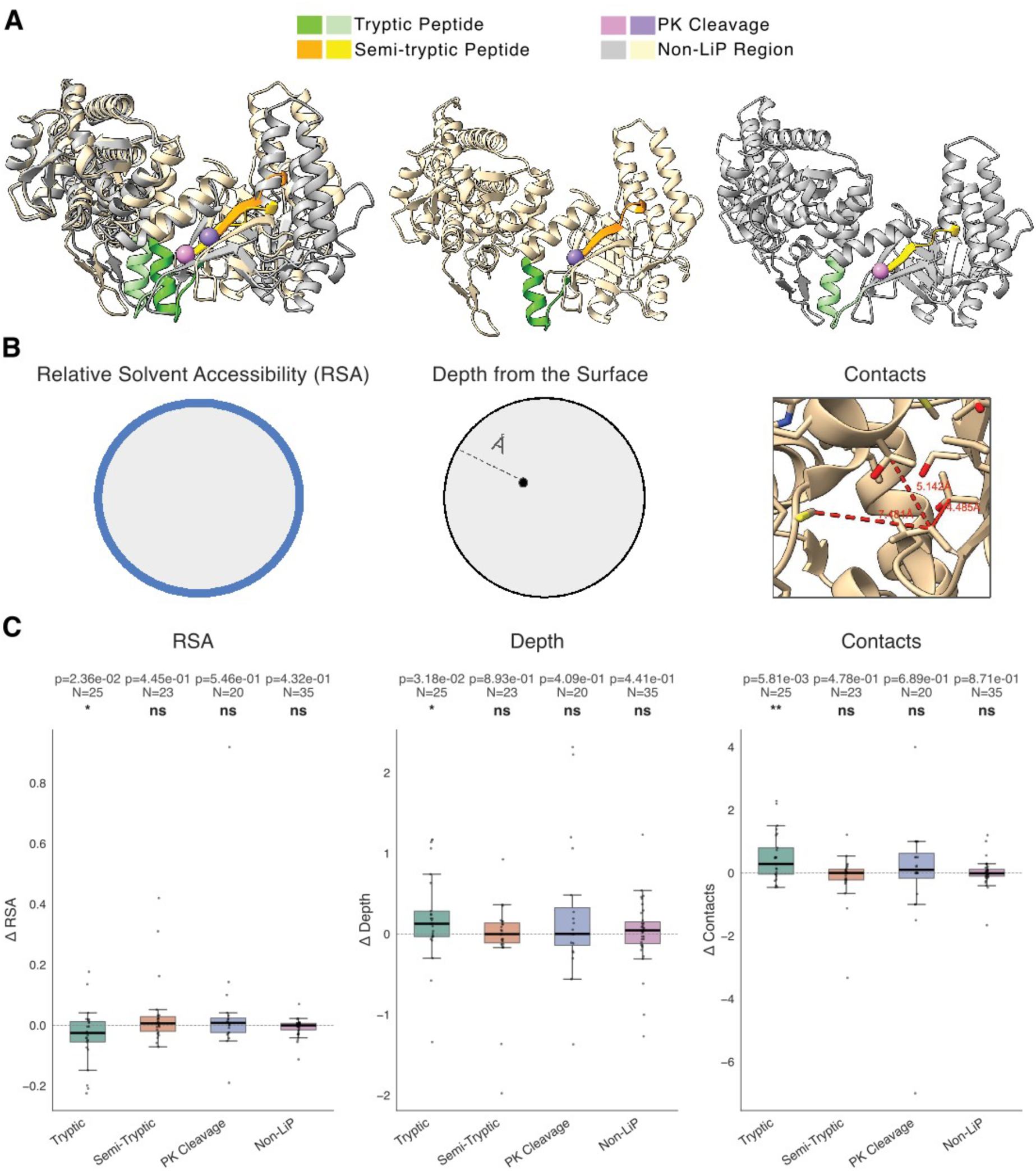
**Structural characterization of the local environment of LiP-responsive protein regions**. A) Representative example of LiP-derived structural readouts mapped onto experimentally determined structures of the mitochondrial 60 kDa heat shock protein HSPD1 in its ATP-bound (PDB ID: 8G7L) and apo (PDB ID: 8G7J) conformations (Braxton et al., 2023). The two conformations are shown superimposed (left) and separately (middle and right). Regions covered by fully tryptic and semi-tryptic LiP-responsive peptides are highlighted in green and orange/yellow, respectively. Individual PK cleavage positions inferred from semi-tryptic peptides are represented as purple spheres. B) Schematic representation of the three residue-level structural descriptors used to characterize the local structural environment: relative solvent accessibility (RSA), residue depth from the protein surface and local contact number. C) Protein-level differences in relative solvent accessibility (ΔRSA), residue depth (ΔDepth) and contact number (ΔContacts) between ligand-bound and reference conformations (Δ = ligand-bound − reference), grouped according to the different LiP-derived structural readouts. Protein-level values were obtained by averaging residue-level differences across the corresponding residues within each protein. Boxes represent the interquartile range (IQR; 25th–75th percentile), horizontal lines indicate the median, and whiskers extend to the most extreme values within 1.5 times the IQR. Individual protein-level values are overlaid. The number of proteins (N) in each group is indicated above the corresponding box plot. Statistical significance was assessed using a two-sided Wilcoxon signed-rank test against zero. Reported p-values are nominal and were not adjusted for multiple testing (ns, not significant; ns, not significant; * P < 0.05, ** P < 0.01, *** P < 0.001, **** P < 0.0001).

As expected, the three structural descriptors exhibited moderate to strong pairwise Pearson correlations across residues resolved in both experimental conformations (RSA and contact number, r = −0.74; residue depth and contact number, r = 0.59; RSA and residue depth, r = −0.53), reflecting the relationship between solvent exposure, residue burial and local packing. However, the descriptors were not fully redundant. We first examined their absolute values across the different LiP-derived structural readouts by pooling residue-level values from both experimental conformations (**Supplementary Figure S1**). Residues covered by fully tryptic LiP-responsive peptides tended to be more solvent exposed and less deeply buried than those associated with the other structural readouts, as indicated by their higher RSA and lower residue depth.

We next investigated whether the local structural environment of LiP-responsive regions changes systematically upon ligand binding. For each structural descriptor, we calculated the difference between ligand-bound and reference conformations at individual residue positions (Δ = ligand-bound − reference) and averaged these differences across residues associated with each structural readout within individual proteins (**Figure 2C**, see Methods). Residues covered by fully tryptic LiP-responsive peptides exhibited significant directional changes across all three descriptors based on nominal p-values: a decrease in RSA, an increase in residue depth and an increase in contact number. Together, these changes indicate reduced solvent exposure and increased local packing in the ligand-bound conformation. In contrast, neither residues covered by semi-tryptic LiP-responsive peptides nor the individual PK cleavage positions inferred from these peptides exhibited significant directional changes in any of the three descriptors. Similarly, no significant changes were observed at the protein level for residues covered by non-LiP peptides. Analyses performed at the residue and peptide levels broadly supported the trends observed at the protein level, although the statistical significance of individual descriptors varied across aggregation levels (**Supplementary Figure S2**).

Thus, among the different LiP-derived structural readouts investigated, fully tryptic LiP-responsive peptides exhibited the most consistent directional changes in the local structural environment. We therefore asked whether these structural signatures could be exploited to discriminate ligand-bound from reference conformations.

### Discrimination of experimentally determined conformational states using LiP-derived structural signatures

Based on the directional changes in structural descriptors observed in LiP-responsive regions (**Figure 2C**), we next investigated whether these structural signatures could be exploited to discriminate experimentally determined ligand-bound and reference conformations. For each structural pair, using structural descriptor values averaged at the protein level, we assessed whether the ligand-bound conformation exhibited the expected changes in the local structural environment: increased residue depth, increased contact number or decreased relative solvent accessibility. In addition to evaluating each descriptor individually, we implemented a majority-vote approach in which a conformational pair was considered correctly classified when at least two of the three descriptors changed in the expected direction.

Residues covered by fully tryptic LiP-responsive peptides provided the most consistent discrimination between ligand-bound and reference conformations, with a classification accuracy of 68% for each individual structural descriptor and 72% when the three descriptors were combined using the majority-vote approach (N = 25; **Figure 3**). In contrast, classification accuracies obtained using residues covered by semi-tryptic peptides, inferred PK cleavage positions or non-LiP peptides were generally closer to the random classification baseline of 50%.

**Figure 3.**
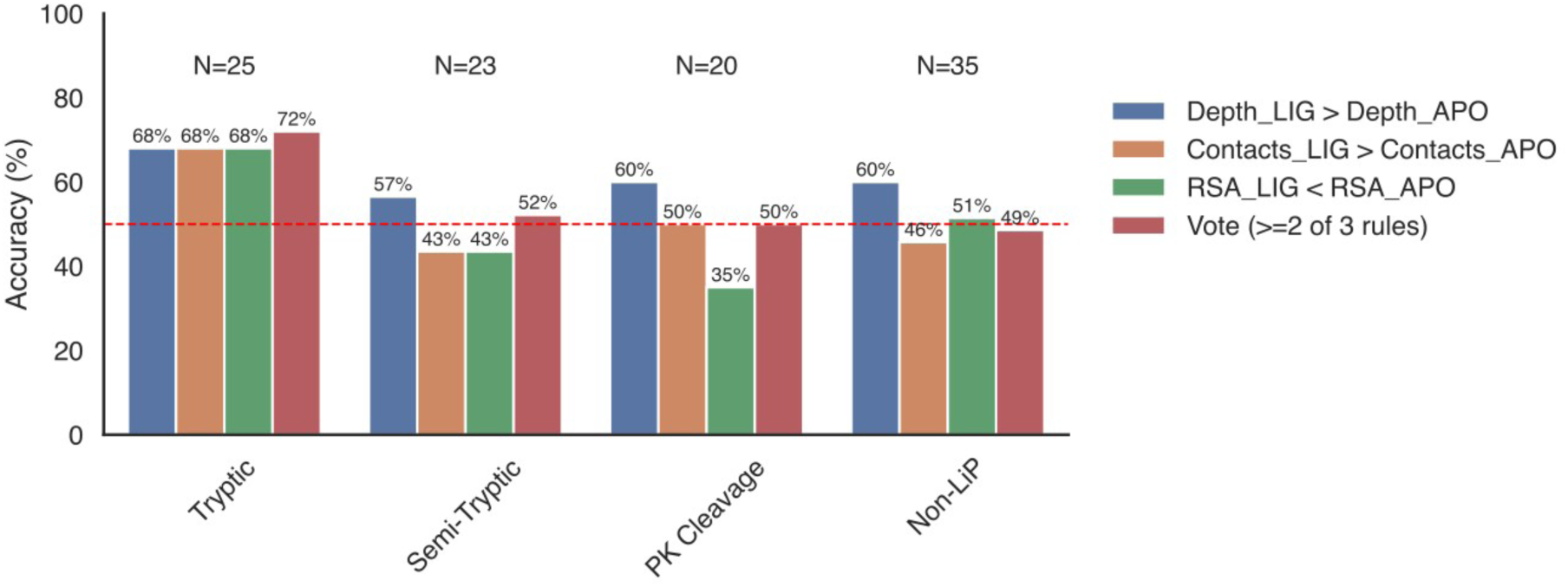
Discrimination of experimentally determined conformational states using LiP-derived structural signatures. Classification accuracy of individual structural descriptors and their combination in discriminating ligand-bound (LIG) from reference (APO) conformations. For each structural pair, classification was considered correct when the ligand-bound conformation exhibited the expected directional change in residue depth (Depth_LIG > Depth_APO), contact number (Contacts_LIG > Contacts_APO) or relative solvent accessibility (RSA_LIG < RSA_APO). The majority-vote approach required at least two of the three criteria to be satisfied. Protein-level structural descriptor values were obtained by averaging the corresponding residue-level values within each structural readout. Classification accuracy was calculated separately for residues covered by fully tryptic LiP-responsive peptides, residues covered by semi-tryptic LiP-responsive peptides, inferred PK cleavage positions and residues covered by non-LiP peptides. The number of proteins (N) is indicated above each group. The dashed red line indicates the random classification baseline (50%).

To assess whether the observed differences in classification performance could be attributed to differences in protein composition between the fully tryptic and non-LiP groups, we repeated the analysis using only proteins represented in both groups (21 proteins; **Supplementary Figure S3**). The discriminatory performance of fully tryptic LiP-responsive regions was largely preserved, with a classification accuracy of 71% using the majority-vote approach, compared with 33% for non-LiP regions.

Together, these results support the use of fully tryptic LiP-responsive regions to discriminate ligand-associated conformational states and provide a rationale for integrating multiple structural descriptors when ranking alternative protein conformations.

### Structural diversity of AI-generated conformational ensembles

Having established the discriminatory potential of LiP-derived structural signatures using experimentally determined structures, we next investigated whether the same structural principles could be exploited to interpret computationally generated conformational ensembles. Recent advances in deep learning have enabled the generation of multiple structurally plausible conformations for individual proteins. Here, we used BioEmu (Lewis et al., 2025) to investigate whether LiP-derived accessibility signatures could help identify ligand-associated conformations within such ensembles. Based on the results obtained with experimentally determined structures (**Figures 2 and 3**), we focused our analysis on regions covered by fully tryptic LiP-responsive peptides. To ensure sufficient experimental coverage for the structural analysis, we selected six proteins for which at least three fully tryptic LiP-responsive peptides were identified: four proteins from the ATP dataset (ACTG1, HSPD1, IMPDH2 and EIF2AK2) and two kinases from the staurosporine dataset (CHEK1 and IRAK4) (**Table 1**). For each protein, 100 candidate conformations were generated using BioEmu, with the final ensemble size varying depending on the number of models retained after physical filtering and subsequent structural processing (see Methods).

**Table 1.** Proteins modelled with BioEmu.

| **UniProt ID** | **Protein name** | **Gene name** | **N of Tryptic peptides** | **Dataset** |
|---|---|---|---|---|
| O14757 | Serine/threonine-protein kinase Chk1 | CHEK1 | 5 | Staurosporine |
| P10809 | 60 kDa heat shock protein | HSPD1 | 3 | ATP |
| P12268 | Inosine-5’-monophosphate dehydrogenase 2 | IMPDH2 | 8 | ATP |
| P19525 | Double-stranded RNA-activated kinase | EIF2AK2 | 5 | ATP |
| P63261 | Actin 2 | ACTG1 | 5 | ATP |
| Q9NWZ3 | Interleukin-1 receptor-associated kinase 4 | IRAK4 | 5 | Staurosporine |

Before investigating whether LiP-derived structural signatures could discriminate alternative conformations within the generated ensembles, we first assessed whether these ensembles contained conformations resembling the experimentally determined ligand-bound and reference states. Each BioEmu-generated model was aligned to both experimental structures using TM-align (**Figure 4**). Global structural similarity was quantified using the TM-score, which ranges from 0 to 1, with higher values indicating greater structural similarity. For each model, we calculated the difference between its TM-scores relative to the ligand-bound and reference structures (ΔTM = TM_LIG − TM_APO). Positive and negative ΔTM values therefore indicate greater global structural similarity to the ligand-bound and reference conformations, respectively. Because TM-score describes global structural similarity, ΔTM provides a coarse measure of relative similarity to the two experimental states rather than a direct assessment of structural agreement within LiP-responsive regions.

**Figure 4.**
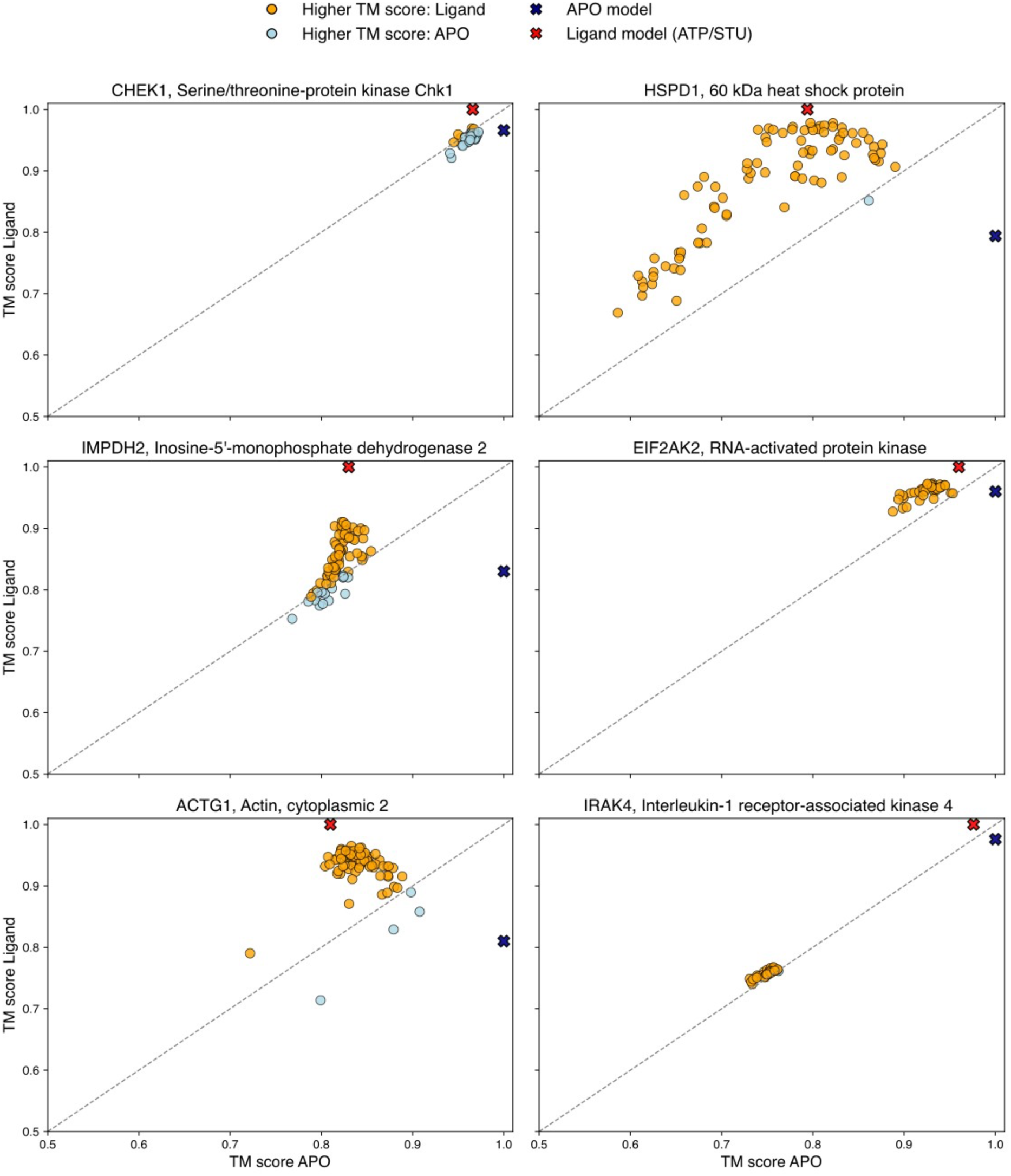
Structural diversity of BioEmu-generated conformational ensembles relative to experimentally determined structures. Each panel shows the global structural similarity of BioEmu-generated conformations to the corresponding experimentally determined reference (APO, x-axis) and ligand-bound (LIG, y-axis) structures, quantified using the TM-score. APO denotes the reference conformation, which is not necessarily ligand-free in the staurosporine dataset. Each circle represents an individual BioEmu-generated model. Models are colored according to their relative structural similarity to the two experimental conformations: orange indicates a higher TM-score relative to the ligand-bound structure, whereas light blue indicates a higher TM-score relative to the reference structure. Red and dark blue crosses represent the positions of the experimentally determined ligand-bound and reference structures, respectively, in the same TM-score space. The dashed diagonal line indicates equal structural similarity to both experimental conformations.

The magnitude of the structural differences between the two experimental conformations varied considerably across proteins. For several kinases, including CHEK1, EIF2AK2 and IRAK4, the experimental structures were globally similar, whereas larger structural differences were observed for HSPD1, IMPDH2 and ACTG1 (**Figure 4**).

The structural diversity of the BioEmu-generated ensembles also varied substantially across proteins. For CHEK1 and EIF2AK2, the generated models clustered within relatively narrow regions of conformational space. HSPD1 and ACTG1 exhibited greater structural diversity, although most generated conformations were more similar to the ligand-bound experimental structure. IMPDH2 displayed a broader representation of models resembling either experimental state. In contrast, the IRAK4 ensemble exhibited limited structural diversity and relatively low similarity to both experimental structures, with TM-scores of approximately 0.74–0.75 (**Figure 4**).

Overall, the generated ensembles contained a larger proportion of ligand-like than reference-like conformations, although the extent of this imbalance varied across proteins. Importantly, greater relative similarity to one experimental conformation does not necessarily imply that the corresponding state was adequately sampled. These observations highlight two challenges in the interpretation of computationally generated conformational ensembles: relevant conformational states may not be adequately sampled, and even when alternative states are represented, their relevance to a particular biochemical condition cannot be established from ensemble generation alone. We therefore investigated whether experimentally derived LiP signatures could provide a basis for ranking the conformations within these ensembles.

### Ranking AI-generated conformations using LiP-derived structural signatures

Based on the consistent directional changes observed in fully tryptic LiP-responsive regions of experimentally determined structures (**Figures 2 and 3**), we sought a framework capable of integrating reduced solvent accessibility, increased residue depth and increased local packing into a single interpretable score for ranking alternative conformations. Given the limited number of proteins with experimentally characterized conformational states, we opted for a multi-criteria ranking strategy rather than training a supervised classifier. Specifically, we employed the Technique for Order Preference by Similarity to Ideal Solution (TOPSIS), which integrates multiple criteria by evaluating their relative distances from ideal and anti-ideal solutions (Chakraborty, 2022).

The application of TOPSIS to our structural descriptors is illustrated in **Figure 5A**. For each residue covered by a fully tryptic LiP-responsive peptide, we defined an ideal solution characterized by minimal RSA, maximal residue depth and maximal contact number, reflecting the structural signature associated with ligand binding in our experimental benchmark. The anti-ideal solution was defined by the opposite values of these descriptors. For each residue position, a TOPSIS closeness coefficient was calculated for each generated conformation based on its relative distance from these two solutions, assigning equal weights to the three structural descriptors. The resulting residue-level coefficients were subsequently averaged to obtain a single score for each model (see Methods). To facilitate comparison of conformations within individual ensembles, TOPSIS scores were standardized separately for each protein using Z-score normalization. Positive Z-scores therefore indicate greater consistency with the ligand-associated structural signature relative to other models in the same ensemble, whereas negative Z-scores indicate lower consistency with this signature. For classification purposes, models with positive and negative TOPSIS Z-scores were assigned as ligand-like and reference-like, respectively, and these assignments were evaluated against the conformational preferences inferred from the sign of ΔTM.

**Figure 5.**
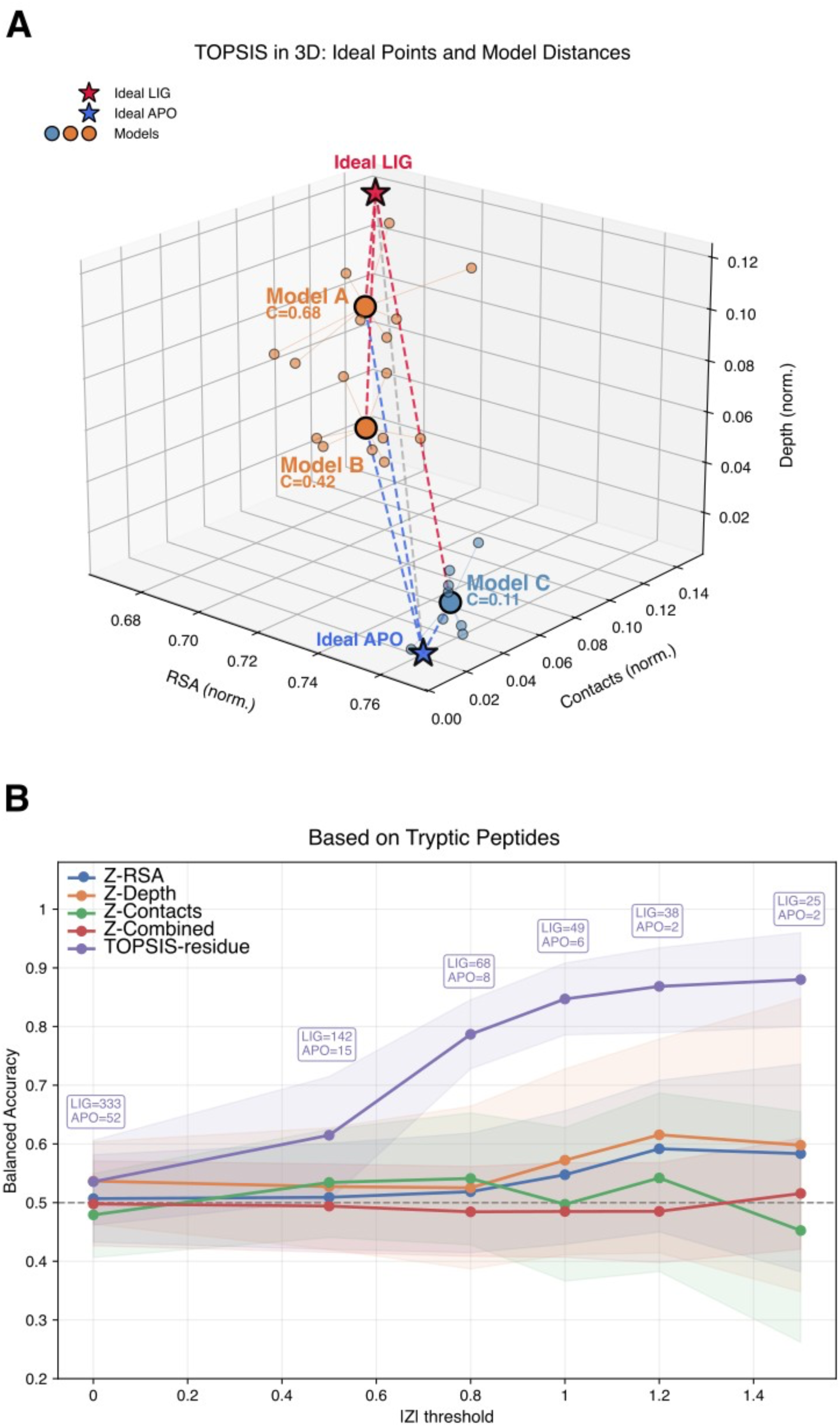
**Ranking of BioEmu-generated conformations using LiP-derived structural signatures**. A) Schematic representation of the Technique for Order Preference by Similarity to Ideal Solution (TOPSIS) applied to residue-level structural descriptors. The three-dimensional feature space is defined by normalized relative solvent accessibility (RSA), residue depth and contact number. Based on the structural trends observed in fully tryptic LiP-responsive regions, the ligand-associated ideal solution (red star, Ideal LIG) is defined by minimal RSA, maximal residue depth and maximal contact number, whereas the anti-ideal solution (blue star, Ideal APO) is defined by the opposite descriptor values. Dashed lines illustrate the Euclidean distances from the ideal and anti-ideal solutions. The TOPSIS closeness coefficient (C) quantifies the relative proximity to the ideal solution. Closeness coefficients were calculated independently at each residue position covered by fully tryptic LiP-responsive peptides and subsequently averaged across these positions to obtain a model-level TOPSIS score (see Methods). B) Classification performance of TOPSIS compared with individual structural descriptors (RSA, residue depth and contact number) and their linear combination (Z_Combined_ = −Z_RSA_ + Z_Depth_ + Z_Contacts_). Classification was evaluated by comparing the conformational assignments derived from each scoring strategy with those based on the relative TM-scores of the models against the experimental ligand-bound and reference structures. Balanced accuracy was calculated as the average of the classification accuracies for ligand-like and reference-like models, thereby accounting for the unequal representation of the two conformational classes. Balanced accuracy is shown as a function of increasing absolute Z-score thresholds (|Z|), retaining progressively smaller subsets of models with more extreme scores. The numbers of ligand-like (LIG) and reference-like (APO) models retained at each threshold are indicated for TOPSIS. The dashed horizontal line indicates the random classification baseline (balanced accuracy = 0.5). Shaded areas indicate 95% confidence intervals obtained by stratified bootstrap resampling (2,000 iterations, with separate resampling within the ligand-like and reference-like classes; see Methods). Statistical evaluation and protein-level sensitivity analyses are reported in Supplementary Figure S5.

We next evaluated whether rankings based on LiP-derived structural signatures agreed with the conformational preferences determined from the experimental structures using ΔTM. We compared the performance of TOPSIS with that of the individual structural descriptors and their linear combination (ZCombined=-Z_RSA_+Z_Depth_+Z_Contacts_), using balanced accuracy to account for the unequal representation of ligand-like and reference-like conformations within the generated ensembles (**Figure 5B**). When all models were considered, classification performance was close to the random classification baseline. However, restricting the analysis to models with more extreme TOPSIS Z-scores increased balanced accuracy to 0.79 at |Z| ≥ 0.8 (N = 76) and 0.85 at |Z| ≥ 1.0 (N = 55), both significantly above chance according to a one-sided global permutation test (nominal p = 0.002 for both thresholds; **Figure 5B** and **Supplementary Figure S5C**). At these thresholds, approximately 20% and 14% of the analyzed models were retained, respectively. Comparable increases in balanced accuracy were not observed for the individual structural descriptors or their linear combination. Thus, higher balanced accuracy was achieved at the expense of ensemble coverage, with particularly few reference-like conformations retained at higher thresholds.

To investigate whether the observed classification performance was specifically associated with the selection of LiP-responsive protein regions, we repeated the TOPSIS analysis using residues covered by non-LiP peptides (**Supplementary Figure S4**). No significant classification performance was observed at any of the Z-score thresholds examined, supporting the contribution of LiP-informed residue selection to the discrimination of conformational states.

We further assessed the robustness of the classification performance at the individual protein level and its sensitivity to protein composition (**Supplementary Figure S5**). At a Z-score threshold of |Z| ≥ 0.8, sequential exclusion of individual proteins from the analysis, without recalculating the TOPSIS scores, did not substantially reduce the overall balanced accuracy (**Supplementary Figure S5A**), suggesting that the observed performance was not driven exclusively by a single protein. Moreover, the observed balanced accuracies remained significantly above chance according to a one-sided permutation test in which conformational labels were shuffled independently within each protein, thereby preserving protein-specific class balance (|Z| ≥ 0.8, nominal p = 0.003; |Z| ≥ 1.0, nominal p = 0.018; **Supplementary Figure S5C**). However, the limited representation of both conformational classes within individual ensembles prevented the calculation of protein-specific balanced accuracy for several proteins at more stringent thresholds.

To examine the relationship between LiP-derived rankings and experimentally determined conformational preferences for individual proteins, we compared TOPSIS Z-scores with ΔTM values across the six generated ensembles (**Figure 6**). The extent of agreement between these two measures varied across proteins. For ACTG1, which exhibited one of the largest ranges of ΔTM values, higher TOPSIS Z-scores generally corresponded to conformations more similar to the ligand-bound experimental structure, whereas several reference-like conformations received negative scores. For other proteins, the limited representation of reference-like conformations or the small structural differences between the experimental states complicated the evaluation of classification performance. Together, these observations provide proof of principle that experimentally derived LiP accessibility signatures can be exploited to prioritize ligand-associated conformations within AI-generated protein ensembles, while highlighting the dependence of this approach on the structural diversity of the generated models.

**Figure 6.**
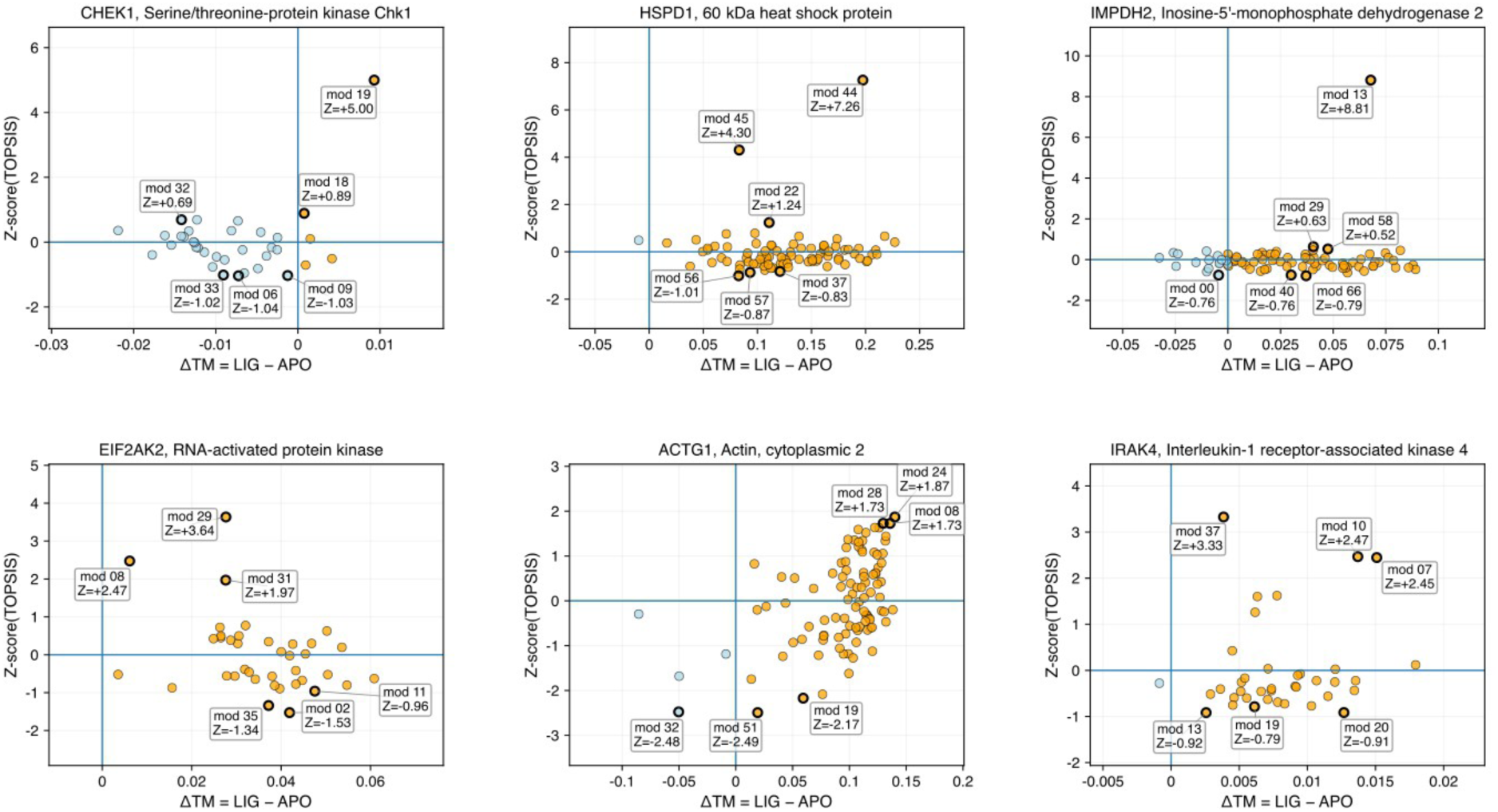
Agreement between LiP-derived conformational rankings and experimental structural similarity across individual proteins. For each of the six proteins, the standardized TOPSIS score derived from fully tryptic LiP-responsive regions is plotted against the difference in TM-score between the ligand-bound and reference experimental structures (ΔTM = TM_LIG − TM_APO). Each circle represents an individual BioEmu-generated conformation. Orange and light blue circles indicate models with greater global structural similarity to the ligand-bound and reference structures, respectively. Positive TOPSIS Z-scores indicate greater consistency with the ligand-associated structural signature relative to other models in the same ensemble, whereas negative values indicate lower consistency with this signature. Positive and negative ΔTM values indicate greater global structural similarity to the ligand-bound and reference structures, respectively. ΔTM reflects relative structural similarity to the two experimental conformations rather than absolute structural agreement with either conformation. Horizontal and vertical lines indicate Z = 0 and ΔTM = 0, delineating regions of agreement and disagreement between the two measures. Selected models are annotated with their identifiers and TOPSIS Z-scores.

### Evaluation using an independent ATP LiP-MS dataset

To assess the robustness of the approach across distinct LiP-MS experimental conditions, we repeated the analytical pipeline using an independent ATP dataset generated from K562 whole-cell lysates using an eight-point ligand concentration series, rather than the HeLa nuclear lysates used in the primary ATP dataset (see Methods). The staurosporine dataset remained unchanged between the two analyses.

We examined the absolute structural properties and Cα displacement of LiP-responsive regions (**Supplementary Figure S6**), as well as ligand-dependent changes in the three structural descriptors (**Supplementary Figure S7**). t the protein level, residues covered by fully tryptic LiP-responsive peptides exhibited a significant decrease in RSA and an increase in residue depth based on nominal, unadjusted p-values, consistent with the structural trends observed in the primary dataset, whereas changes in contact number did not reach statistical significance. The majority-vote approach discriminated experimentally determined conformational states with an accuracy of 70%, compared with 72% in the primary dataset (**Supplementary Figure S8**).

We subsequently evaluated TOPSIS-based ranking of BioEmu-generated conformations (Supplementary Figure S9). At a Z-score threshold of |Z| ≥ 0.8, TOPSIS achieved a balanced accuracy of 0.78 (N = 60), comparable to that obtained with the primary dataset (0.79). Classification performance remained statistically significant when conformational labels were permuted within individual proteins (nominal p = 0.020), and leave-one-protein-out sensitivity analysis indicated that the observed performance was not driven exclusively by a single protein (**Supplementary Figure S10**). In contrast, TOPSIS-based ranking using non-LiP regions did not yield statistically significant classification performance at any of the Z-score thresholds examined.

Together, these results indicate that the principal structural signatures and their utility for prioritizing alternative conformations were largely preserved despite differences in the ATP LiP-MS experimental conditions.

## Discussion

A central challenge in the use of AI-generated protein ensembles is not only to generate alternative conformations but also to identify which of these conformations are most consistent with a defined biochemical condition. Here, we show that limited proteolysis coupled with mass spectrometry (LiP-MS) can contribute to addressing this challenge by providing experimentally derived accessibility signatures that report on ligand-dependent structural changes. By mapping LiP-responsive peptides onto experimentally determined protein structures, we identified a recurring pattern of ligand-associated structural changes involving reduced solvent accessibility, increased residue depth and increased local packing. These structural trends were most apparent in regions covered by fully tryptic LiP-responsive peptides and provided a basis for discriminating experimentally determined conformational states. We subsequently exploited these observations to rank alternative conformations within AI-generated protein ensembles.

Our findings have implications for the structural interpretation of LiP-MS data. Although LiP directly probes susceptibility to proteolysis, the changes in peptide abundance observed upon ligand binding can be associated with measurable changes in the local structural environment of the corresponding protein regions. Interestingly, the most consistent directional changes were observed for fully tryptic LiP-responsive peptides rather than for semi-tryptic peptides or their inferred PK cleavage positions. This observation is somewhat counterintuitive, as the non-tryptic termini of semi-tryptic peptides directly identify positions of proteolytic cleavage under native conditions. Changes in the abundance of fully tryptic peptides, in contrast, indirectly report on the susceptibility of the corresponding protein regions to PK cleavage. One possible explanation is that the abundance of fully tryptic peptides integrates the effects of potential cleavage events across a protein segment, whereas semi-tryptic peptide formation depends on proteolysis at a particular position. The latter may be influenced by highly localized structural properties, sequence-dependent protease preferences or conformational dynamics that are not adequately captured by the structural descriptors considered here. Furthermore, structural changes associated with semi-tryptic peptides may be more heterogeneous in their directionality. Whether the discriminatory advantage observed for fully tryptic peptides extends across other ligands, proteases and experimental conditions remains to be established.

The complementary nature of solvent accessibility, residue depth and contact number prompted us to integrate these descriptors into a single score for ranking alternative protein conformations. Rather than developing a supervised classifier, we employed TOPSIS as an interpretable multi-criteria ranking strategy informed by the structural trends observed in the experimental benchmark. This choice was motivated both by the limited number of proteins with matched LiP coverage and experimentally determined conformational states and by the aim of maintaining a direct relationship between the experimentally derived structural signatures and the resulting conformational rankings. The three structural descriptors were assigned equal weights, avoiding the need to optimize their relative contributions using the available benchmark. TOPSIS achieved higher balanced accuracy than the individual structural descriptors or their simple linear combination at intermediate Z-score thresholds, whereas the corresponding analysis of non-LiP regions did not yield statistically significant classification performance. These observations support the relevance of experimentally informed residue selection for conformational ranking. Importantly, the underlying principle is not restricted to TOPSIS, and larger experimental datasets may enable the development of alternative scoring strategies that integrate additional structural descriptors or account for protein-specific accessibility signatures.

The increase in balanced accuracy observed at more stringent TOPSIS Z-score thresholds was accompanied by a substantial reduction in the number of models retained for classification. Balanced accuracies of 79% and 85% were achieved when retaining approximately 20% and 14% of the analyzed models, respectively. This *trade-off* suggests that LiP-derived accessibility signatures may be particularly useful for prioritizing subsets of computationally generated conformations rather than assigning a definitive biochemical identity to every model in an ensemble. Such experimentally informed prioritization could facilitate the selection of structural models for subsequent biochemical characterization, molecular simulations or more detailed structural investigations. Notably, comparable discriminatory performance was obtained at an intermediate Z-score threshold when the primary ATP LiP-MS dataset was replaced with a dataset generated under distinct experimental conditions, despite quantitative differences in the underlying structural signatures. The absence of statistically significant classification performance using non-LiP regions was also reproduced in this alternative analysis. Although this analysis does not constitute a fully independent validation of the framework, as the staurosporine dataset remained unchanged, it supports the robustness of the approach to differences in experimental conditions.

Our analysis also highlights the distinction between two challenges in the interpretation of computationally generated protein ensembles: sampling relevant conformational states and identifying which of the sampled conformations are associated with a particular biochemical condition. The approach presented here addresses the latter and therefore depends on the conformational diversity of the generated ensembles. Across the proteins investigated, BioEmu frequently sampled a restricted conformational space, with a larger representation of ligand-like than reference-like conformations. However, greater relative similarity to a ligand-bound structure does not necessarily indicate that the corresponding experimental conformation has been adequately sampled. In some cases, such as IRAK4, the generated models exhibited relatively low structural similarity to both experimental conformations. Similar tendencies toward preferential sampling of particular conformational states have been reported for AlphaFold2-derived ensembles (Saldaño et al., 2022) and BioEmu-generated structures (Lewis et al., 2025). Such an imbalance may reflect, at least in part, the representation of different conformational states in experimentally determined structural datasets or the tendency of generative models to sample particular regions of conformational space. Although the relative contributions of these factors cannot be resolved from the present analysis, the absence or limited representation of relevant conformations imposes an inherent limitation on downstream ranking strategies. Future improvements in conformational sampling, or the integration of experimental information during ensemble generation, may therefore expand the applicability of LiP-guided conformational annotation.

A further consideration is the difference in structural scales captured by LiP-MS and the benchmarking strategy used here. LiP-MS reports on local changes in proteolytic susceptibility, whereas the TM-score quantifies global structural similarity. Consequently, a model that globally resembles an experimentally determined ligand-bound structure may not necessarily reproduce the local structural changes detected by LiP-MS. Conversely, local agreement with LiP-derived accessibility signatures may occur without substantial changes in global structural similarity. This distinction is particularly relevant for proteins whose experimentally determined conformational states are closely related. Future studies incorporating structural comparisons specifically within LiP-responsive regions may provide a more direct assessment of the agreement between experimentally derived accessibility signatures and computationally generated conformations.

Several additional limitations should be considered. The directional structural signatures used for conformational ranking were established using a benchmark of experimentally determined structures and were not independently validated across unseen protein families. Furthermore, the statistical analyses of structural descriptor changes and classification performance across Z-score thresholds were exploratory, and the reported p-values were not adjusted for multiple testing. The individual protein-level structural descriptor changes did not retain statistical significance following multiple-testing correction and should therefore be interpreted as directional trends rather than universal features of ligand binding. The analysis of AI-generated conformations was restricted to six proteins selected on the basis of sufficient LiP peptide coverage and the availability of experimentally determined reference structures. Although within-protein permutation tests and leave-one-protein-out sensitivity analyses indicated that the pooled classification performance was not driven exclusively by a single protein, these analyses do not constitute independent validation on previously unseen proteins. Moreover, bootstrap confidence intervals were estimated by resampling models within conformational classes rather than at the protein level. The limited number of proteins and the unequal representation of conformational states within individual ensembles therefore preclude broader conclusions regarding generalizability. Beyond the number of LiP-responsive peptides, their spatial distribution across the protein structure may also influence the ability to discriminate alternative conformations, particularly in proteins undergoing localized rearrangements or relative movements between domains. Establishing the experimental coverage required for reliable conformational ranking and evaluating the approach across a broader range of protein–ligand interactions will be important objectives for future studies.

Overall, our results extend the application of LiP-MS from detecting ligand-dependent structural changes to providing experimentally grounded information for interpreting computationally generated protein ensembles. Unlike structural approaches that provide explicit geometric restraints, LiP-MS reports condition-dependent changes in proteolytic accessibility that can be translated into structural signatures for evaluating alternative conformations. Its contribution therefore lies not in replacing structural modeling or determining atomic-resolution structures, but in providing experimental evidence for assigning biochemical meaning to structural hypotheses generated by modern ensemble methods. Given the ability of LiP-MS to interrogate many proteins in parallel, this framework offers a potential route toward condition-specific conformational annotation across larger protein sets, provided that sufficient experimental coverage and relevant conformational sampling are available.

## Materials and Methods

### Cell culture

All cells were cultured at 37°C in a humidified incubator with 5% CO₂. HeLa cells (a gift from the Selbach laboratory) were maintained in DMEM GlutaMAX (Gibco) supplemented with 10% fetal bovine serum (FBS, Gibco). Human K562 cells (a gift from the Selbach laboratory) were cultured in RPMI-1640 (Gibco, R8758) supplemented with 10% fetal bovine serum (FBS, Gibco). All cells were tested for mycoplasma contamination.

### ATP HeLa nuclear lysate dataset

HeLa native nuclear cell lysates were prepared according to Dignam et al. (Dignam et al., 1983) and aliquoted in equivalent volumes containing 100 µg of protein. A fresh ATP stock solution (500 mM in 100 mM HEPES buffer) was prepared and adjusted to pH 7.6. Nuclear lysates were incubated for 10 min at 25 °C with ATP in the following concentrations: 5 mM, 1 mM, 0.5 mM, 0.1 mM, and a control DMSO. Experiments were performed in quadruplicate.

Proteinase K from *Tritirachium album* (Sigma-Aldrich) was added simultaneously to all the proteome–metabolite samples at a proteinase K to substrate mass ratio of 1:100 and incubated at 25 °C for 5 min. Digestion reactions were stopped by heating samples for 4 min at 98 °C in a thermocycler, followed by the addition of sodium deoxycholate (Sigma-Aldrich) to a final concentration of 5%.

For the two newly generated ATP datasets, protein fragments from the limited proteolysis step were reduced with 5 mM Tris(2-carboxyethyl)phosphine (Thermo Fisher Scientific) for 30 min at 37°C and then alkylated by incubating for 30 min at 25°C with 20 mM iodoacetamide (Sigma-Aldrich) in the dark. Samples were diluted with 0.1 M ammonium bicarbonate to a final concentration of 2% sodium deoxycholate and pre-digested with lysyl endopeptidase (Wako Chemicals) at an enzyme-substrate ratio of 1:100 for 4 h at 37°C. Digestions were completed by treatment with sequencing-grade porcine trypsin (Promega) at an enzyme-substrate ratio of 1:100 for 16 h at 37°C and a final sodium deoxycholate concentration of 1%. Trypsin was inactivated by formic acid that lowered the pH to < 2. Acidified peptide mixtures were loaded onto Sep-Pak C18 desalting column, eluted with 35% acetonitrile-0.1% formic acid and dried in a vacuum centrifuge. Samples were kept at -20°C and resolubilized in 3% acetonitrile and 0.1% formic acid, prior to analysis by mass spectrometry.

### ATP K562 cellular lysate dataset

To confirm the robustness of our findings, an additional ATP dataset was generated using K562 whole-cell lysate prepared as described earlier (Koudelka et al., 2025). Here the native buffer (100 mM HEPES, 150 mM KCl, pH 7.5) was supplemented with 10 mM MgCl2. Lysates were incubated for 30 min at 25 °C with ATP in the following concentrations: 10 mM, 5 mM, 1 mM, 0.5 mM, 0.2 mM, 0.1 mM and 0.01 mM and a control (0 mM). Limited proteolysis was performed as described above. Experiments were performed in quadruplicate.

### Staurosporine K562 cellular lysate dataset

The staurosporine-treated LiP dataset was previously generated and published as a Direct DIA dataset in Koudelka et al. (Koudelka et al., 2025). Briefly, K562 cell lysates were subjected to limited proteolysis using proteinase K in the presence of increasing concentrations of staurosporine, followed by LC–MS/MS analysis in data-independent acquisition (DIA) mode. Experiments were performed in triplicate.

Staurosporine-induced conformational changes were captured by monitoring dose-dependent changes in peptide abundance across an eight-point concentration series (0.1–50,000 nM). Peptides exhibiting sigmoidal dose–response behavior were interpreted as reporting on ligand-dependent structural rearrangements.

### MS analysis

The ATP HeLa nuclear lysate dataset was acquired on a Q Exactive HF-X mass spectrometer (Thermo Fisher Scientific) equipped with a nanoelectrospray ion source and a nano-flow LC system (Easy-nLC 1200, Thermo Fisher Scientific). Peptides were separated with a fused silica capillary column (25 cm) with inner diameter of 75 μm packed in house with 1.9 μm C18 beads (Dr. Maisch Reprosil-Pur 120). For LC fractionation, buffer A was 3% Acetonitrile (ACN) and 0.1% formic acid and buffer B was 0.1% formic acid in 90% ACN and the peptides were separated by a 2 h non-linear gradient at a flow rate of 250 nl/min with increasing volumes of buffer B mixed into buffer A. For data-dependent acquisition (DDA) for spectral library generation, the samples (1 μg) from each condition (5 mM, 1 mM, 0.5 mM, 0.1 mM ATP and control) + additional 2 samples from 5mM ATP and control condition were injected independently at a concentration of 1 mg/ml. The DDA-MS acquisition method for spectral library generation consisted of a MS1 scan from 350 to 1650 m/z at a resolution of 60,000 followed by the acquisition of MS2 of the top 15 precursors at a resolution of 15,000. The data independent acquisition (DIA)-MS method consisted of a survey MS1 scan from 350 to 1650 m/z at a resolution of 120,000 followed by the acquisition of DIA isolation windows. A total of 40 variable-width DIA segments were acquired at a resolution of 30,000. The DIA isolation setup included a 0.5 m/z overlap between windows.

The spectral library was built by searching the DDA-MS measurements in Spectromine 2 (Biognosys AG), against the *Homo sapiens* proteome Uniprot FASTA database (isoforms included, updated on 2020/10/15). Briefly, the digest type was set to semi-specific, Trypsin/P. Considered modifications include the carbamidomethylation of cysteine as a fixed one, and the oxidation of methionine as well as acetylation at protein N-terminus as variable ones. Up to 2 missed cleavages were allowed. DIA-MS measurements were analyzed by library-based searches with Spectronaut 14.0 (Biognosys AG) and searched against the same *Homo sapiens* proteome Uniprot FASTA database. Briefly, the digest type was set to semi-specific, Trypsin/P. Retention time prediction type was dynamic iRT (extraction window adjusted based on the dynamic iRT calibration along the gradient) and the correction factor for window 1. Mass calibration was set to local mass calibration. Considered modifications include the carbamidomethylation of cysteine as a fixed one, and the oxidation of methionine as well as acetylation at protein N-terminus as variable ones. The false discovery rate (FDR) was set to 1% at both the peptide precursor and protein levels. Peptide length was set to a minimum of 7. Up to 2 missed cleavages were allowed. Spectronaut’s differential abundance testing (two-sample t-test on log2 values with Storey method correction) was performed comparing the different drug concentrations to vehicle control. Filtered peptides (q-value < 0.01 and an absolute log2 fold change >0.46) were then fitted to a sigmoidal curve across the entire dose range, as described in Piazza et al (Piazza et al., 2020).

The supplementary ATP K562 cellular lysate dataset was acquired on an Orbitrap Exploris 480 mass spectrometer using the same LC and MS settings as above in DIA mode. The DIA runs were used for both spectral library generation and for quantification. The data was searched with Spectronaut 20 (Biognosys AG) against the canonical and reviewed *H. sapiens* proteome (updated on 2023/05/26) with the sequences of trypsin (porcine) and lysyl endopeptidase (Lysobacter enzymogenes) appended. Other search settings were maintained as described previously.

Finally the staurosporine dataset was acquired on an Orbitrap Exploris 480 mass spectrometer (Thermo Fisher Scientific) with the Direct DIA method and analyzed using Spectronaut 18.0 (Biognosys AG), as described in Koudelka et al. (Koudelka et al., 2025).

### Identification and classification of LiP-responsive peptides

Peptides exhibiting ligand-dependent changes in abundance and satisfying the sigmoidal dose–response fitting criteria (Pearson correlation coefficient r ≥ 0.75) were classified as LiP-responsive.

LiP-responsive peptides were further distinguished according to their proteolytic termini as fully tryptic peptides, with both termini consistent with tryptic specificity, or semi-tryptic peptides, with only one terminus consistent with tryptic specificity. For semi-tryptic peptides, the residue position corresponding to the non-tryptic terminus was additionally extracted as a proxy for the inferred PK cleavage position. These positions were analyzed separately as residue-level structural features derived from semi-tryptic peptides rather than as independent experimental measurements.

Quantified peptides that did not exhibit sigmoidal dose–response behavior were classified as non-LiP peptides and used as an internal reference.

### Assembly of the structural benchmark dataset

The structural benchmark dataset was generated by matching proteins identified in our LiP-MS experiments with experimentally determined three-dimensional structures deposited in the Protein Data Bank (PDB) (Berman et al., 2000). The PDB was queried in September 2025 for both the ATP and staurosporine datasets.

For the ATP dataset, we selected proteins for which both a ligand-free (*apo*) structure and a structure bound to ATP, a non-hydrolyzable ATP analogue (e.g., AMPPNP), or ADP were available. For the staurosporine dataset, we selected kinases for which structures corresponding to both the staurosporine-bound inhibited state and an active kinase conformation were available. The latter were frequently crystallized in complex with ATP analogues or ADP. Throughout this study, we therefore use the term reference conformation to indicate the absence of the ligand of interest rather than necessarily the absence of any bound ligand.

Only proteins for which the two conformational states could be unambiguously assigned based on PDB annotations and manual inspection were retained. Structural pairs were selected primarily through manual inspection of the experimentally determined conformations. Global structural similarity between the selected conformations was quantified using TM-align (see below). Most structural pairs exhibited TM-scores below 0.98, with three exceptions: two pairs with TM-scores of approximately 0.982 and one corresponding to HSPA5, with a TM-score of 0.99. The latter was retained because the conformational differences between the two structures had been explicitly characterized in the original publication. Structural pairs containing unresolved regions were retained provided that the LiP-mapped regions were sufficiently resolved in both conformations.

The resulting benchmark dataset comprised 34 proteins from the ATP dataset and eight kinases from the staurosporine dataset. One protein, serine/threonine-protein kinase 24 (STK24), was represented in both datasets, yielding 41 unique proteins and 42 protein–ligand comparisons. The complete list of proteins and corresponding PDB structures, together with the TM-scores quantifying global structural similarity between the selected conformations, is provided in Supplementary Table 1.

### BioEmu model generation

Six proteins from the structural benchmark dataset for which at least three fully tryptic LiP-responsive peptides were identified were selected for conformational ensemble generation (Table 1). For each selected protein, 100 conformational models were generated using BioEmu (Lewis et al., 2025) with default settings. The built-in physical filtering step was retained to exclude sterically implausible or physically unstable structures. As a consequence, the number of retained models varied between proteins and, in some cases, was substantially reduced (e.g., to 35 models for serine/threonine-protein kinase CHEK1). A total of 385 models were included in the subsequent conformational ranking analysis of the primary dataset.

Following model generation, side chain reconstruction and equilibration were performed using H-Packer (Visani et al., 2023) and subsequently refined by local energy minimization to obtain physically consistent conformations suitable for structural analysis, as suggested in the documentation (https://github.com/microsoft/BioEmu).

### Residue-level structural metrics

Structural descriptors were calculated for individual protein chains, excluding bound ligands and additional chains within biological assemblies. Three residue-level structural descriptors were considered:

*Relative Solvent Accessibility (RSA)*. per-residue RSA was calculated using mkdssp (Hekkelman et al., 2025; Kabsch & Sander, 1983) and normalized by the maximum theoretical solvent accessibility for each residue type. RSA values range from 0 to 1, where 0 corresponds to a fully buried residue with no solvent exposure, and 1 corresponds to a fully exposed residue.

*Residue depth (Depth).* Residue depth was computed using the Residue Depth module in Biopython (Cock et al., 2009), which internally uses the MSMS algorithm (Sanner et al., 1996) to estimate the distance of each residue from the molecular surface. Residue depth is expressed in Å, where values close to 0 indicate surface-exposed residues and larger values indicate progressively more buried residues.

*Contact number (Contacts).* Per-residue contact counts were computed using a distance-based criterion. For each residue, a single representative coordinate was assigned: the Cβ atom was used when present, while the Cα atom was used for glycine. Only residue pairs separated by at least five positions along the sequence were considered, to exclude trivial local contacts arising from chain connectivity. Two residues were considered in contact if the Euclidean distance between their representative atoms was less than 8.0 Å.

Because experimental PDB files may use residue numbering that differs from the standard sequence (e.g., truncations, non resolved regions, author numbering), all residues were mapped to a single reference numbering scheme defined by the Uniprot sequence.

Pairwise Pearson correlations between the three structural descriptors were calculated across residues resolved in both experimental conformations. For the analysis of absolute structural descriptor distributions (Supplementary Figures S1 and S6), values obtained from both ligand-bound and reference conformations were pooled, retaining only residues resolved in both experimental structures.

### Statistical analysis of ligand-dependent structural changes

For each structural descriptor, the difference between ligand-bound and reference conformations (Δ = LIG − APO) was calculated at each individual residue position.

Structural differences were analyzed separately for residues covered by fully tryptic LiP-responsive peptides, residues covered by semi-tryptic LiP-responsive peptides, individual PK cleavage positions inferred from semi-tryptic peptides, and residues covered by non-LiP peptides.

Peptide-level differences were obtained by averaging residue-level differences across individual peptide sequences. Protein-level differences were obtained by averaging residue-level differences across all residues associated with a given structural readout within each protein. For inferred PK cleavage positions, individual residue-level values were retained unchanged in the residue- and peptide-level analyses, whereas protein-level values were obtained by averaging across the corresponding cleavage positions within each protein.

Structural differences were tested against zero using a two-sided Wilcoxon signed-rank test. Tests were performed at three aggregation levels: i) residue, ii) peptide and iii) protein, to evaluate the consistency of the observed directional trends. Reported p-values are nominal and were not adjusted for multiple testing.

Box plots (figure 2 and Supplementary Figure 2) represent the interquartile range (IQR; 25th–75th percentile), horizontal lines indicate the median, and whiskers extend to the most extreme values within 1.5 times the IQR. Individual values are overlaid. Significance levels are indicated as: **** p < 0.0001, *** p < 0.001, ** p < 0.01, * p < 0.05, and ns (not significant).

### Rule-based discrimination of experimentally determined conformational states

To assess the discriminatory potential of the structural descriptors, ligand-dependent differences in relative solvent accessibility, residue depth and contact number were evaluated for each structural pair after averaging the corresponding residue-level differences at the protein level, separately for each LiP-derived structural readout.

Three directional classification rules were defined based on the structural trends observed in the benchmark dataset: increased residue depth (Depth_LIG > Depth_APO), increased contact number (Contacts_LIG > Contacts_APO), and decreased relative solvent accessibility (RSA_LIG < RSA_APO). A fourth classification criterion was defined using a majority-vote approach, whereby a structural pair was considered correctly classified when at least two of the three directional criteria were satisfied.

Classification accuracy was calculated as the proportion of structural pairs correctly classified for each LiP-derived structural readout. A value of 50% was used as the random classification baseline.

To control for differences in protein composition between structural readouts, the analysis was additionally performed on proteins represented in both the fully tryptic LiP-responsive and non-LiP peptide groups (Supplementary Figures S3 and S8).

### Global structural similarity and residue-level Cα displacement

TM-scores were computed using TM-align (Zhang & Skolnick, 2005). For each BioEmu-generated model, structural alignment was performed against both the experimentally determined ligand-bound and reference structures.

The relative global structural similarity of each generated model to the two experimental conformations was quantified as ΔTM = TM_LIG − TM_APO, where TM_LIG and TM_APO denote the TM-scores obtained against the ligand-bound and reference structures, respectively. Models with positive ΔTM values were designated ligand-like, whereas models with negative ΔTM values were designated reference-like. These assignments reflect relative global structural similarity rather than absolute structural agreement with either experimental conformation.

Per-residue Cα displacement was computed as a measure of residue repositioning between the experimentally determined ligand-bound and reference structures. Cα displacement was calculated as follows:

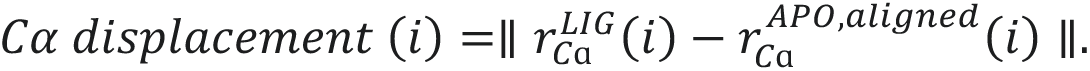

For each protein, both structures were independently mapped onto the UniProt canonical sequence via pairwise sequence alignment to avoid mismatches arising from differences in PDB residue indexing, such as truncations, unresolved regions or author numbering. Residues present in both structures were used for structural superimposition. The ligand-bound structure was superimposed onto the reference structure using Biopython’s Superimposer, and Cα displacement was computed for all shared residues as the Euclidean distance between the corresponding Cα atoms following global structural superimposition.

Cα displacement values are expressed in Å. For visualization in Figure 1B and Supplementary Figure S6A, the y-axis was displayed using an inverse hyperbolic sine (asinh) scale.

### TOPSIS-based model ranking

For a given protein, TOPSIS was applied independently at each residue position covered by fully tryptic LiP-responsive peptides. At each residue position, all structural models within the corresponding protein ensemble were compared using a feature vector comprising relative solvent accessibility (RSA), residue depth and contact number, yielding a per-residue closeness coefficient Cᵣ(m) for each model m.

The ligand-associated ideal and anti-ideal solutions were defined based on the structural trends observed in the experimental benchmark. Fully tryptic LiP-responsive regions exhibited a tendency toward decreased relative solvent accessibility and increased residue depth and local contact number upon ligand binding. Accordingly, the ligand-associated ideal solution was defined as the point with minimal RSA and maximal residue depth and contact number. The anti-ideal solution was defined by maximal RSA and minimal residue depth and contact number.

Prior to ranking the models, the decision matrix was normalized using vector normalization. All three structural descriptors were assigned equal weights. For each model, Euclidean distances to the ideal and anti-ideal solutions were computed, and the residue-level TOPSIS closeness coefficient was calculated as follows:

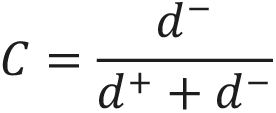

Where d^+^ and d^-^ the Euclidean distances from the ideal and anti-ideal solutions, respectively. The final TOPSIS score for each model was computed as the mean closeness coefficient across all covered residue positions of the model:

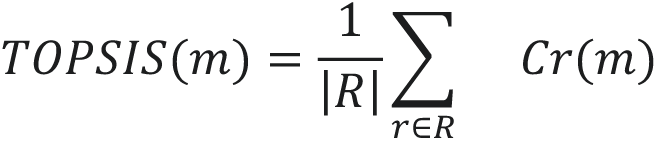

where R is the number of residue positions included in the analysis. This approach integrates structural information at individual residue positions before aggregation at the model level, rather than collapsing structural metrics to protein-level means prior to scoring. To enable comparison across models within the same protein, TOPSIS scores were standardized by computing Z-scores within each protein ensemble:

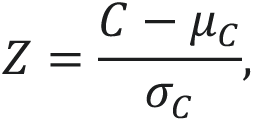

where *μ_C_* and *σ_C_* denote the mean and standard deviation of TOPSIS scores within the corresponding protein ensemble.

Models with positive Z-scores were classified as ligand-like, whereas models with negative Z-scores were classified as reference-like. These assignments were evaluated against the conformational assignments derived from the sign of ΔTM, as described above.

### Comparison with individual structural descriptors and their linear combination

To evaluate the contribution of integrating multiple structural descriptors, TOPSIS-based conformational rankings were compared with rankings based on individual standardized structural descriptors (Z-RSA, Z-Depth and Z-Contacts) and their linear combination (Z-Combined).

The combined score was calculated as:

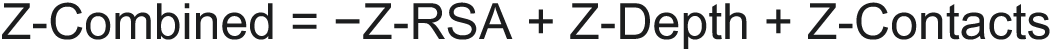

The signs of the individual contributions reflect the directional structural signature observed in the experimental benchmark, namely reduced relative solvent accessibility, increased residue depth and increased contact number in ligand-bound conformations.

Classification performance was evaluated using balanced accuracy across increasing absolute Z-score thresholds, as described below.

### Balanced accuracy evaluation

The ability of LiP-derived structural scores to discriminate ligand-like from reference-like conformations within model ensembles was evaluated using balanced accuracy. For each model, the TOPSIS-derived conformational assignment was based on the sign of the standardized TOPSIS score (Z > 0 for ligand-like and Z < 0 for reference-like), whereas the benchmark assignment was defined by the sign of ΔTM = TM_LIG – TM_APO (positive for ligand-like and negative for reference-like conformations).

Balanced accuracy was calculated as the mean of the classification accuracies for the ligand-like and reference-like classes, thereby accounting for the unequal representation of the two conformational classes:

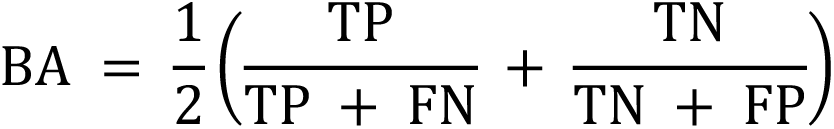

where TP, TN, FP and FN denote true positives, true negatives, false positives and false negatives, respectively, with ligand-like conformations considered the positive class and TM-score-derived assignments used as the benchmark.

Evaluations were performed across several absolute Z-score thresholds (|Z| ≥ 0, 0.5, 0.8, 1.0, 1.2 and 1.5), retaining progressively smaller subsets of models with more extreme scores. Balanced accuracy was considered undefined when only one conformational class was represented among the retained models.

Statistical significance was assessed using two permutation procedures, each comprising 10,000 random label permutations. In the global permutation test, conformational labels were shuffled across all retained models irrespective of protein identity. In the within-protein permutation test, labels were shuffled independently within each protein, thereby preserving protein-specific class balance. In both procedures, pooled balanced accuracy was recalculated for each permutation. One-sided p-values were calculated as the fraction of permuted accuracies greater than or equal to the observed accuracy.

The within-protein permutation p-values are reported under the column heading p (single protein) in Supplementary Figures S5C and S10C. This designation refers to the protein-specific label permutation procedure and not to statistical significance evaluated separately for individual proteins.

Reported permutation p-values are nominal and were not adjusted for multiple testing across Z-score thresholds.

95% confidence intervals were obtained by stratified bootstrap resampling (2,000 iterations), sampling separately within ligand-like and reference-like conformational classes. Bootstrap resampling was performed at the model level, with stratification by conformational class rather than by protein identity.

To assess the sensitivity of the pooled classification performance to any single protein, a leave-one-protein-out sensitivity analysis was performed. Pooled balanced accuracy was recalculated after excluding, in turn, all models belonging to a given protein, without recalculating the TOPSIS scores.

To assess the contribution of experimentally informed residue selection, the conformational ranking and classification analyses were additionally performed using residues covered by non-LiP peptides.

### Evaluation using an independent ATP LiP-MS dataset

To assess the robustness of the analytical framework to differences in LiP-MS experimental conditions, the structural characterization, rule-based discrimination and conformational ranking analyses described above were repeated using the independent eight-point ATP LiP-MS dataset generated from K562 whole-cell lysates. The original staurosporine dataset was retained.

Absolute structural descriptor distributions, ligand-dependent structural differences, rule-based classification accuracies and TOPSIS-based conformational rankings were evaluated using the same analytical procedures described above. Classification performance was additionally assessed using non-LiP regions, global and within-protein permutation tests, and leave-one-protein-out sensitivity analyses.

## Supporting information

The supplementary material contains ten figures:

**Supplementary Figure S1**. Absolute structural properties of residues associated with different LiP-derived structural readouts.

**Supplementary Figure S2**. Ligand-dependent changes in structural descriptors at the residue and peptide levels.

**Supplementary Figure S3**. Discrimination of conformational states using fully tryptic LiP-responsive and non-LiP regions within the same set of proteins.

**Supplementary Figure S4**. Comparison of conformational classification performance using fully tryptic LiP-responsive and non-LiP regions.

**Supplementary Figure S5.** Protein-level evaluation and sensitivity analysis of TOPSIS-based conformational state classification.

**Supplementary Figure S6**. Structural characterization of LiP-responsive regions using the alternative ATP dataset.

**Supplementary Figure S7**. Ligand-dependent changes in structural descriptors using an independent ATP LiP-MS dataset.

**Supplementary Figure S8**. Discrimination of experimentally determined conformational states using an independent ATP LiP-MS dataset.

**Supplementary Figure S9**. Ranking of BioEmu-generated conformations using structural signatures derived from an independent ATP LiP-MS dataset.

**Supplementary Figure S10.** Protein-level evaluation and sensitivity analysis of TOPSIS-based conformational state classification using an independent ATP LiP-MS dataset.

**Supplementary_figure_captions.docx.** Contains the supplementary figure legends

**Supplementary Table 1** contains the proteins and corresponding PDB structures included in the structural benchmark dataset, together with the TM-scores quantifying global structural similarity between the selected experimental conformations.

## Supporting information

all supplementary figures with legends

## Acknowledgements

We thank all group members of the Piazza laboratory for helpful scientific exchange, and the Selbach, Coscia, and Mertins laboratories for continuous scientific exchange on the topic of proteomics. This work was funded by the Helmholtz Young Investigators program of the Helmholtz Association, by the Deutsche Forschungsgemeinschaft (DFG, grant agreement No 535634027), and by the European Research Council (ERC) under the European Union’s Horizon 2020 research and innovation program (grant agreement ERC-STG No 948544). This work was supported by the Wallenberg Academy Fellow program (KAW 2023.0053) and by the SciLifeLab & Wallenberg Data Driven Life Science Program (grant: KAW 2020.0239). The computational resources used for genomics experiments were provided by the National Academic Infrastructure for Supercomputing in Sweden (NAISS) at the PDC Center for High Performance Computing, KTH Royal Institute of Technology, partially funded by the Swedish Research Council.

## Abbreviations

DIA: Data Independent Acquisition
DDA: Data Dependent Acquisition
LiP-MS: Limited Proteolysis coupled with Mass Spectrometry
EC50: half-maximal Effective Concentration
TOPSIS: Technique for Order Preference by Similarity to Ideal Solution
RSA: Relative solvent accessibility

## AI Disclosure Statement

Generative AI tools were used under the supervision of the authors for language refinement, manuscript editing and assistance with the optimization of data analysis scripts. The authors reviewed and verified the resulting text and computational outputs.

## Author contributions

Claudio Bassot and Dovydas Januška: Methodology, software, formal analysis, investigation, visualization, writing – original draft. Eliška Fürst and Tomas Koudelka: Methodology and experiments. Ilaria Piazza: Conceptualization, methodology, supervision, project administration, funding acquisition, writing review and editing.

