## Supplementary material for "Limited proteolysis mass spectrometry guides the biochemical interpretation of AI-generated protein conformational ensembles": all supplementary figures with legends

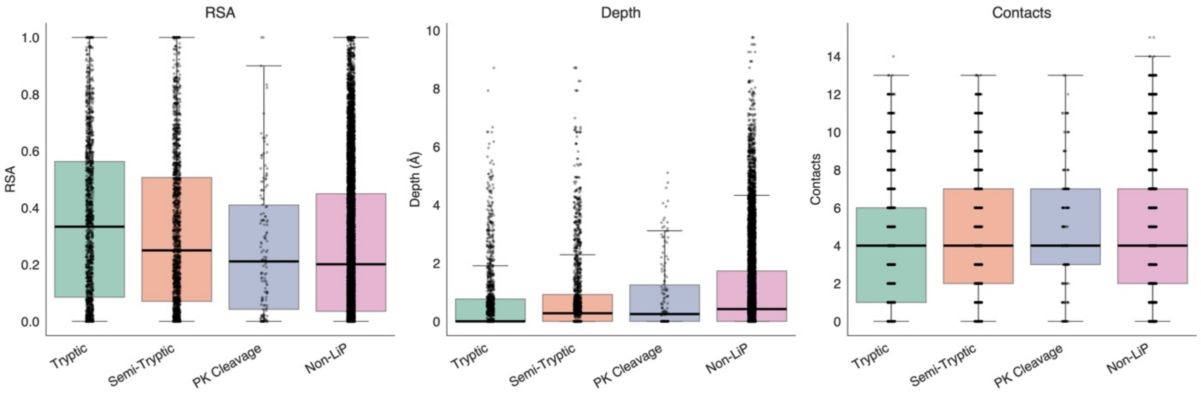


**Supplementary Figure S1. Absolute structural properties of residues associated with different LiP-derived structural readouts.**

Distributions of relative solvent accessibility (RSA), residue depth and contact number for residues covered by fully tryptic LiP-responsive peptides, residues covered by semi-tryptic LiP-responsive peptides, individual PK cleavage positions inferred from semi-tryptic peptides, and residues covered by non-LiP peptides. Structural descriptors were calculated for both ligand-bound and reference conformations. For each residue, structural descriptor values from both the ligand-bound and reference conformations were pooled. Only residues resolved in both experimental structures were included. Boxes represent the interquartile range (IQR; 25th–75th percentile), horizontal lines indicate the median, and whiskers extend to the most extreme values within 1.5 times the IQR. Individual residue-level values are overlaid.

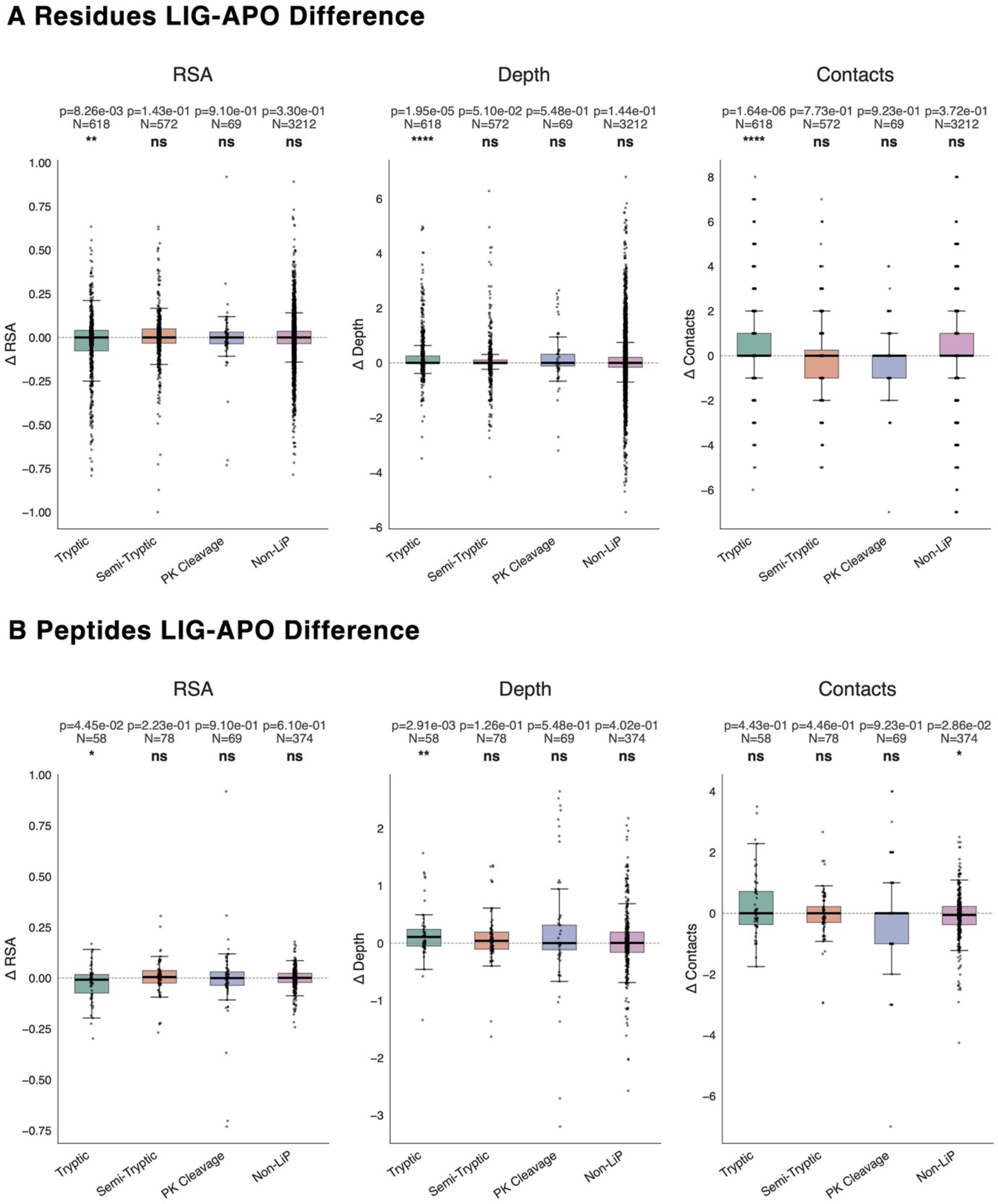


**Supplementary Figure S2. Ligand-dependent changes in structural descriptors at the residue and peptide levels.**

Differences in relative solvent accessibility (ΔRSA), residue depth (ΔDepth) and contact number (ΔContacts) between ligand-bound and reference conformations (Δ = ligand-bound − reference), grouped according to the different LiP-derived structural readouts.

A) Residue-level differences calculated for individual residues covered by fully tryptic, semi-tryptic and non-LiP peptides, and for individual PK cleavage positions inferred from semi-tryptic peptides.

B) Peptide-level differences obtained by averaging residue-level differences across individual peptide sequences. For inferred PK cleavage positions, the individual residue-level values were retained unchanged.

Boxes represent the interquartile range (IQR; 25th–75th percentile), horizontal lines indicate the median, and whiskers extend to the most extreme values within 1.5 times the IQR. Individual values are overlaid. The number of observations (N) in each group is indicated above the corresponding box plot. Statistical significance was assessed using a two-sided Wilcoxon signed-rank test against zero. Reported p-values are nominal and were not adjusted for multiple testing (ns, not significant; * $P < 0.05$, ** $P < 0.01$, *** $P < 0.001$, **** $P < 0.0001$).

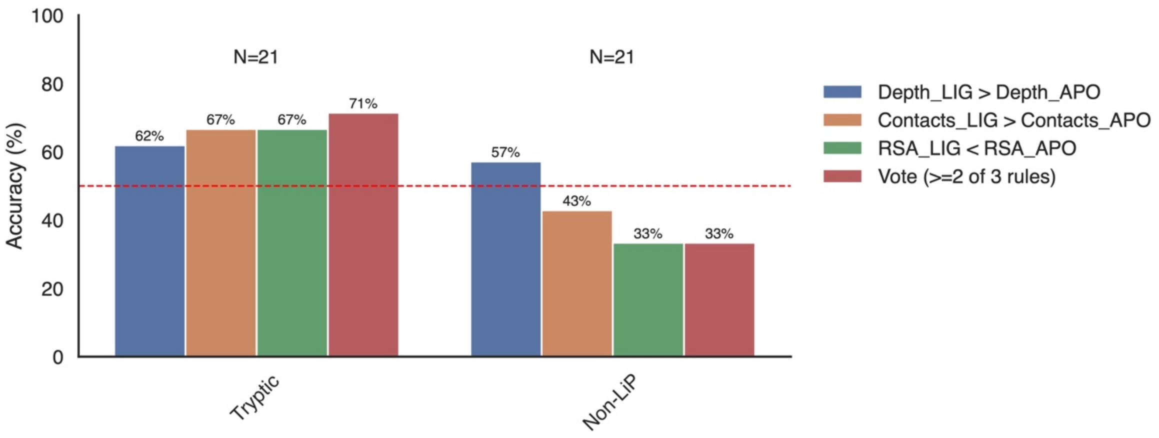


**Supplementary Figure S3. Discrimination of conformational states using fully tryptic LiP-responsive and non-LiP regions within the same set of proteins.**
Classification accuracy of individual structural descriptors and the majority-vote approach, as defined in Figure 3. Structural descriptor values were averaged at the protein level. The analysis was restricted to the 21 proteins represented in both the fully tryptic LiP-responsive and non-LiP peptide groups to control for differences in protein composition. The dashed red line indicates the random classification baseline (50%).

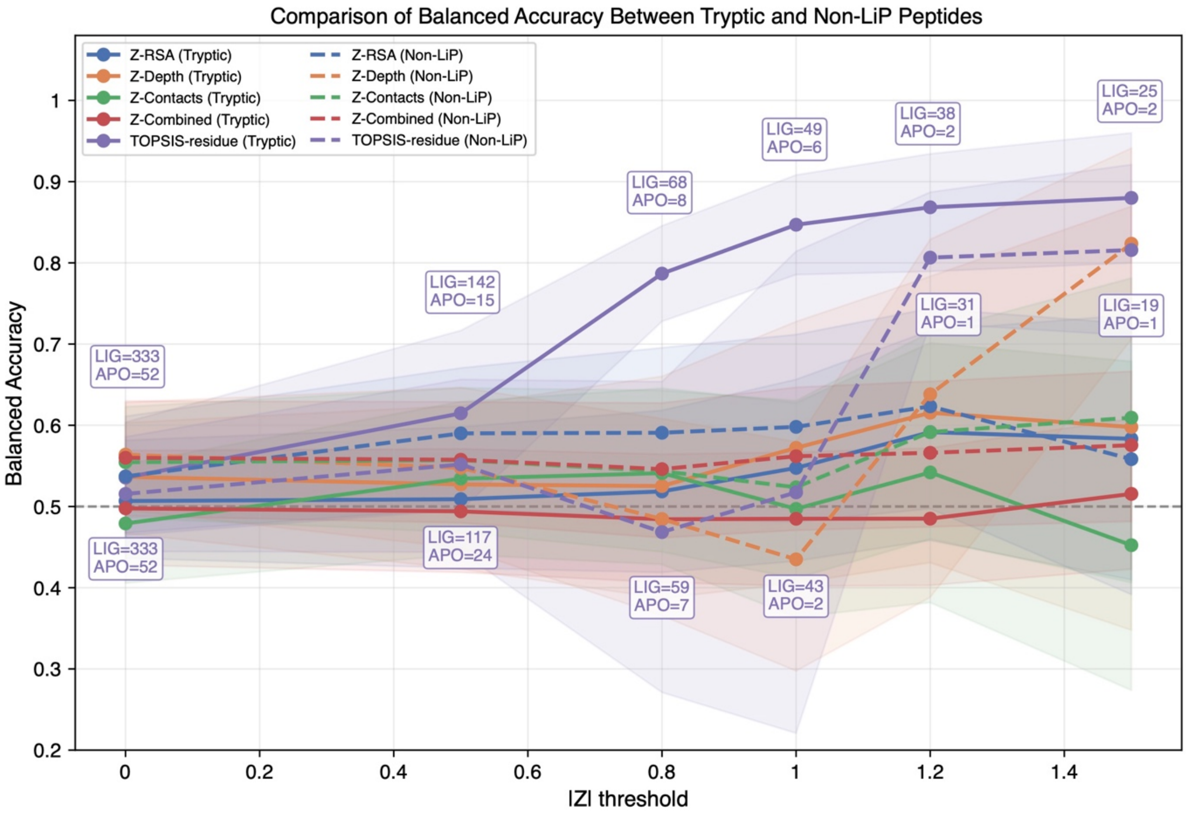


**Supplementary Figure S4. Comparison of conformational classification performance using fully tryptic LiP-responsive and non-LiP regions.**

Balanced accuracy as a function of increasing absolute Z-score thresholds ($|Z|$) for five scoring strategies: individual structural descriptors (Z-RSA, Z-Depth and Z-Contacts), their linear combination (Z-Combined), and residue-level TOPSIS integrating all three descriptors (TOPSIS-residue). Results obtained using residues covered by fully tryptic LiP-responsive peptides and non-LiP peptides are represented by solid and dashed lines, respectively. Conformational assignments were evaluated against the relative global structural similarity of the generated models to the experimentally determined ligand-bound and reference structures, as described in Figure 5. The numbers of ligand-like (LIG) and reference-like (APO) models retained at each threshold are indicated for TOPSIS. The dashed horizontal line indicates the random classification baseline (balanced accuracy = 0.5). Shaded areas indicate 95% confidence intervals obtained by stratified bootstrap resampling (2,000 iterations, with separate resampling within the ligand-like and reference-like classes). Statistical evaluation is reported in Supplementary Figure S5C.

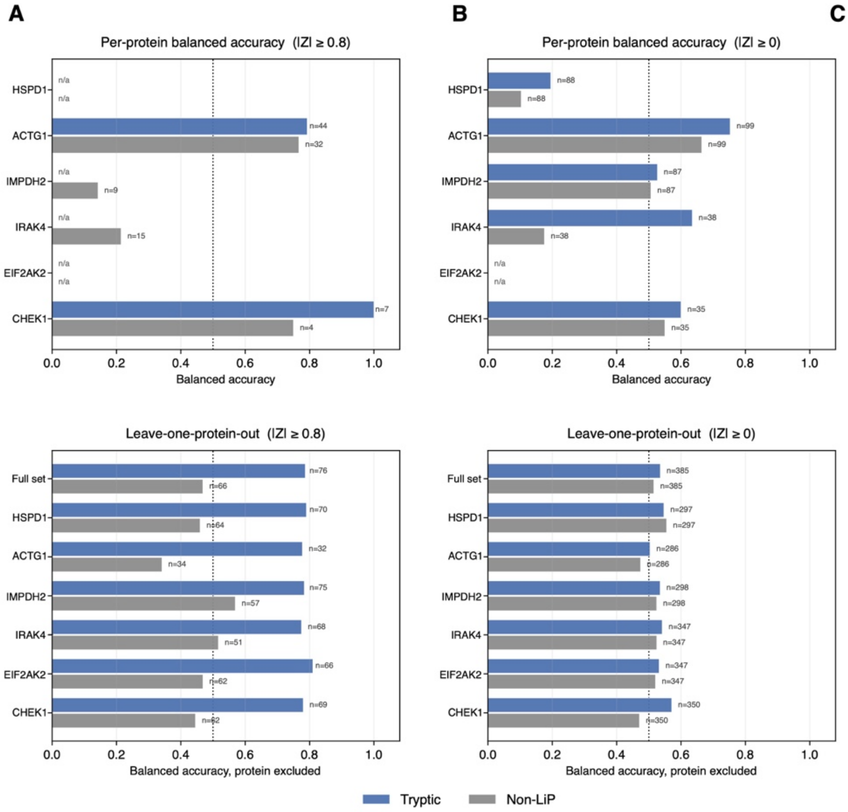


**C**

Tryptic

| \|Z\| | n | Balanced accuracy | p (global) | p (single protein) |
|---|---|---|---|---|
| 0 | 385 | 0.536 | 0.211 | 0.126 |
| **0.5** | **157** | **0.615** | **0.076** | **0.042** |
| **0.8** | **76** | **0.787** | **0.002** | **0.003** |
| **1** | **55** | **0.847** | **0.002** | **0.018** |
| 1.2 | 40 | 0.868 | 0.082 | 0.170 |
| 1.5 | 27 | 0.880 | 0.086 | 0.226 |

Non-LiP

| \|Z\| | n | Balanced accuracy | p (global) | p (single protein) |
|---|---|---|---|---|
| 0 | 385 | 0.516 | 0.394 | 0.526 |
| 0.5 | 141 | 0.552 | 0.255 | 0.301 |
| 0.8 | 66 | 0.469 | 0.764 | 0.718 |
| 1 | 45 | 0.517 | 0.720 | 0.769 |
| 1.2 | 32 | 0.806 | 0.392 | 0.518 |
| 1.5 | 20 | 0.816 | 0.389 | 0.706 |

**Supplementary Figure S5. Protein-level evaluation and sensitivity analysis of TOPSIS-based conformational state classification.**

A) Individual protein-level balanced accuracy (upper panel) and leave-one-protein-out sensitivity analysis (lower panel) for models retained at a Z-score threshold of $|Z| \geq 0.8$.

B) Corresponding analyses performed without Z-score filtering ($|Z| \geq 0$).

For the leave-one-protein-out analysis, pooled balanced accuracy was recalculated after sequential exclusion of all models belonging to each individual protein, without recalculating the TOPSIS scores. Results obtained using residues covered by fully tryptic LiP-responsive peptides and non-LiP peptides are shown in blue and grey, respectively. The number of models included in each analysis (n) is indicated alongside the corresponding bar. Balanced accuracy was undefined when only one conformational class was represented among the retained models (n/a). Dotted vertical lines indicate the random classification baseline (balanced accuracy = 0.5).

C) Balanced accuracy, number of retained models (n) and corresponding permutation p-values across increasing absolute Z-score thresholds for TOPSIS rankings based on fully tryptic LiP-responsive and non-LiP regions Statistical significance was assessed using one-sided permutation tests with 10,000 label permutations, either across all models irrespective of protein identity [p (global)] or independently within each protein [p (single protein)]. In the latter case, conformational labels were shuffled separately within each protein to preserve protein-specific class balance, and pooled balanced accuracy was recalculated across all retained models. Thus, p (single protein) refers to the within-protein permutation procedure rather than to statistical significance assessed for individual proteins. Reported p-values are nominal and were not adjusted for multiple testing.

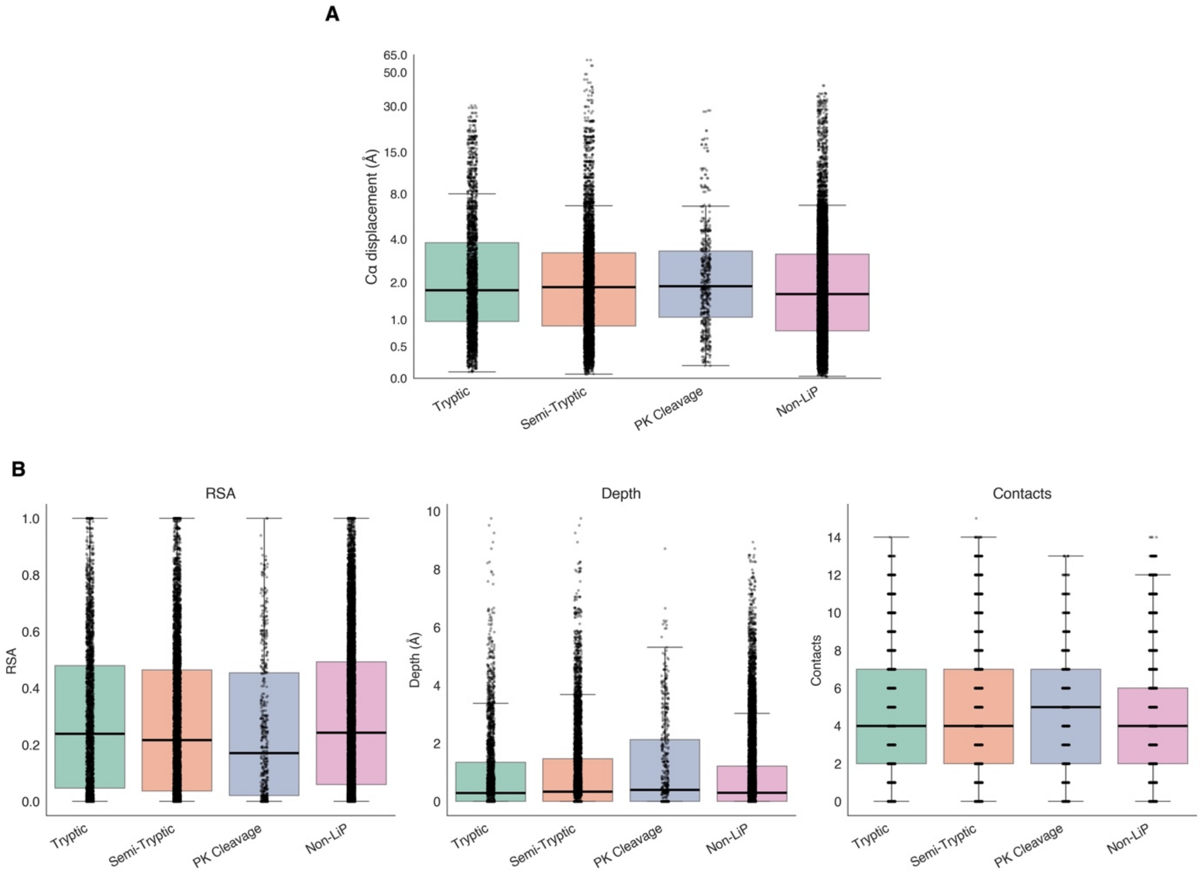


**Supplementary Figure S6. Structural characterization of LiP-responsive regions using an independent ATP LiP-MS dataset.**

A) Distribution of Cα displacement between ligand-bound and reference conformations, calculated for individual residues following global structural superimposition and expressed in Å.

B) Distributions of absolute values of the three residue-level structural descriptors: relative solvent accessibility (RSA), residue depth and contact number. Structural descriptors were calculated for both ligand-bound and reference conformations. Values from both conformations were pooled, and only residues resolved in both experimental structures were included.

Results are grouped according to the different LiP-derived structural readouts: residues covered by fully tryptic LiP-responsive peptides, residues covered by semi-tryptic LiP-responsive peptides, individual PK cleavage positions inferred from semi-tryptic peptides, and residues covered by non-LiP peptides. Boxes represent the interquartile range (IQR; 25th–75th percentile), horizontal lines indicate the median, and whiskers extend to the most extreme values within 1.5 times the IQR. Individual residue-level values are overlaid. The y-axis in panel A uses an inverse hyperbolic sine (asinh) scale to accommodate the wide dynamic range of the data.

The analysis was performed using an independent ATP LiP-MS dataset generated from K562 whole-cell lysates using an eight-point ligand concentration series, while retaining the original staurosporine dataset.

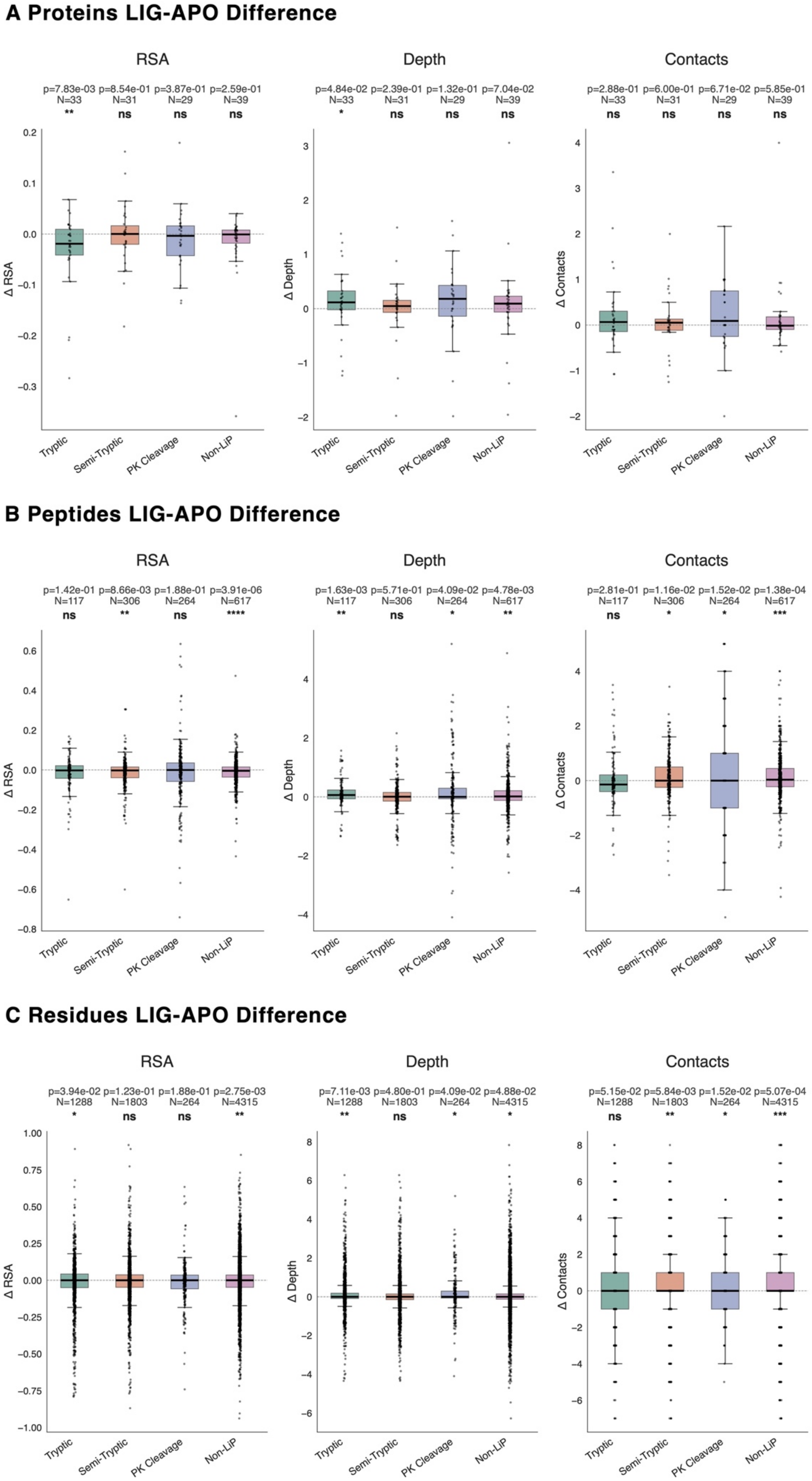

A Proteins LIG-APO Difference
RSA
p=7.83e-03 N=33 **
p=8.54e-01 N=31 ns
p=3.87e-01 N=29 ns
p=2.59e-01 N=39 ns
Δ RSA
0.2
0.1
0.0
−0.1
−0.2
−0.3
Tryptic
Semi-Tryptic
PK Cleavage
Non-LiP
Depth
p=4.84e-02 N=33 *
p=2.39e-01 N=31 ns
p=1.32e-01 N=29 ns
p=7.04e-02 N=39 ns
Δ Depth
3
2
1
0
−1
−2
Tryptic
Semi-Tryptic
PK Cleavage
Non-LiP
Contacts
p=2.88e-01 N=33 ns
p=6.00e-01 N=31 ns
p=6.71e-02 N=29 ns
p=5.85e-01 N=39 ns
Δ Contacts
4
3
2
1
0
−1
−2
Tryptic
Semi-Tryptic
PK Cleavage
Non-LiP
B Peptides LIG-APO Difference
RSA
p=1.42e-01 N=117 ns
p=8.66e-03 N=306 **
p=1.88e-01 N=264 ns
p=3.91e-06 N=617 ****
Δ RSA
0.6
0.4
0.2
0.0
−0.2
−0.4
−0.6
−0.8
Tryptic
Semi-Tryptic
PK Cleavage
Non-LiP
Depth
p=1.63e-03 N=117 **
p=5.71e-01 N=306 ns
p=4.09e-02 N=264 *
p=4.78e-03 N=617 **
Δ Depth
4
2
0
−2
−4
Tryptic
Semi-Tryptic
PK Cleavage
Non-LiP
Contacts
p=2.81e-01 N=117 ns
p=1.16e-02 N=306 *
p=1.52e-02 N=264 *
p=1.38e-04 N=617 ***
Δ Contacts
4
2
0
−2
−4
Tryptic
Semi-Tryptic
PK Cleavage
Non-LiP
C Residues LIG-APO Difference
RSA
p=3.94e-02 N=1288 *
p=1.23e-01 N=1803 ns
p=1.88e-01 N=264 ns
p=2.75e-03 N=4315 **
Δ RSA
1.00
0.75
0.50
0.25
0.00
−0.25
−0.50
−0.75
−1.00
Tryptic
Semi-Tryptic
PK Cleavage
Non-LiP
Depth
p=7.11e-03 N=1288 **
p=4.80e-01 N=1803 ns
p=4.09e-02 N=264 *
p=4.88e-02 N=4315 *
Δ Depth
8
6
4
2
0
−2
−4
−6
Tryptic
Semi-Tryptic
PK Cleavage
Non-LiP
Contacts
p=5.15e-02 N=1288 ns
p=5.84e-03 N=1803 **
p=1.52e-02 N=264 *
p=5.07e-04 N=4315 ***
Δ Contacts
8
6
4
2
0
−2
−4
−6
Tryptic
Semi-Tryptic
PK Cleavage
Non-LiP

**Supplementary Figure S7. Ligand-dependent changes in structural descriptors using an independent ATP LiP-MS dataset.**

Differences in relative solvent accessibility (ΔRSA), residue depth (ΔDepth) and contact number (ΔContacts) between ligand-bound and reference conformations ($\Delta = \text{LIG} - \text{APO}$), grouped according to the different LiP-derived structural readouts.

A) Protein-level differences obtained by averaging residue-level differences across residues associated with each structural readout within individual proteins.

B) Peptide-level differences obtained by averaging residue-level differences across individual peptide sequences. For inferred PK cleavage positions, individual residue-level values are retained unchanged from the residue-level analysis.

C) Residue-level differences calculated for individual residues covered by fully tryptic, semi-tryptic and non-LiP peptides, and for individual PK cleavage positions inferred from semi-tryptic peptides.

Boxes represent the interquartile range (IQR; 25th–75th percentile), horizontal lines indicate the median, and whiskers extend to the most extreme values within 1.5 times the IQR. Individual values are overlaid. The number of observations (N) in each group is indicated above the corresponding box plot. Statistical significance was assessed using a two-sided Wilcoxon signed-rank test against zero. Reported p-values are nominal and were not adjusted for multiple testing (ns, not significant; * $p < 0.05$, ** $p < 0.01$, *** $p < 0.001$, **** $p < 0.0001$).

The analysis was performed using the independent eight-point ATP LiP-MS dataset and the original staurosporine dataset.

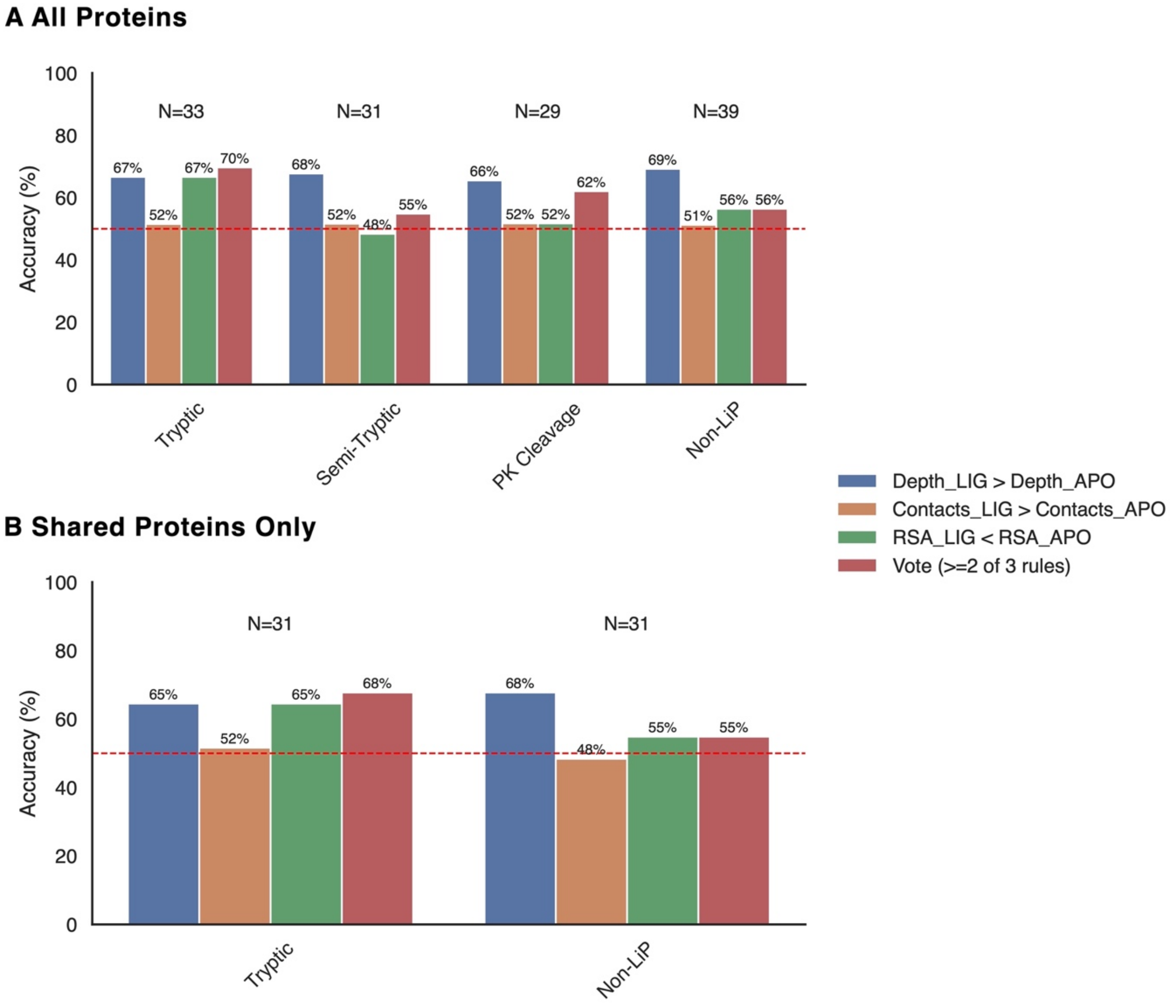


**Supplementary Figure S8. Discrimination of experimentally determined conformational states using an independent ATP LiP-MS dataset.**

Classification accuracy of individual structural descriptors and their combination in discriminating ligand-bound (LIG) from reference (APO) conformations, using the directional criteria defined in Figure 3: increased residue depth, increased contact number and decreased relative solvent accessibility in the ligand-bound conformation. The majority-vote approach required at least two of the three criteria to be satisfied. Protein-level structural descriptor values were obtained by averaging the corresponding residue-level values within each structural readout.

A) Classification accuracy across the different LiP-derived structural readouts in the structural benchmark dataset.

B) Classification accuracy restricted to the 31 proteins represented in both the fully tryptic LiP-responsive and non-LiP peptide groups, controlling for differences in protein composition.

The number of proteins (N) is indicated above each group. Dashed red lines indicate the random classification baseline (50%). The analysis was performed using the independent eight-point ATP LiP-MS dataset and the original staurosporine dataset.

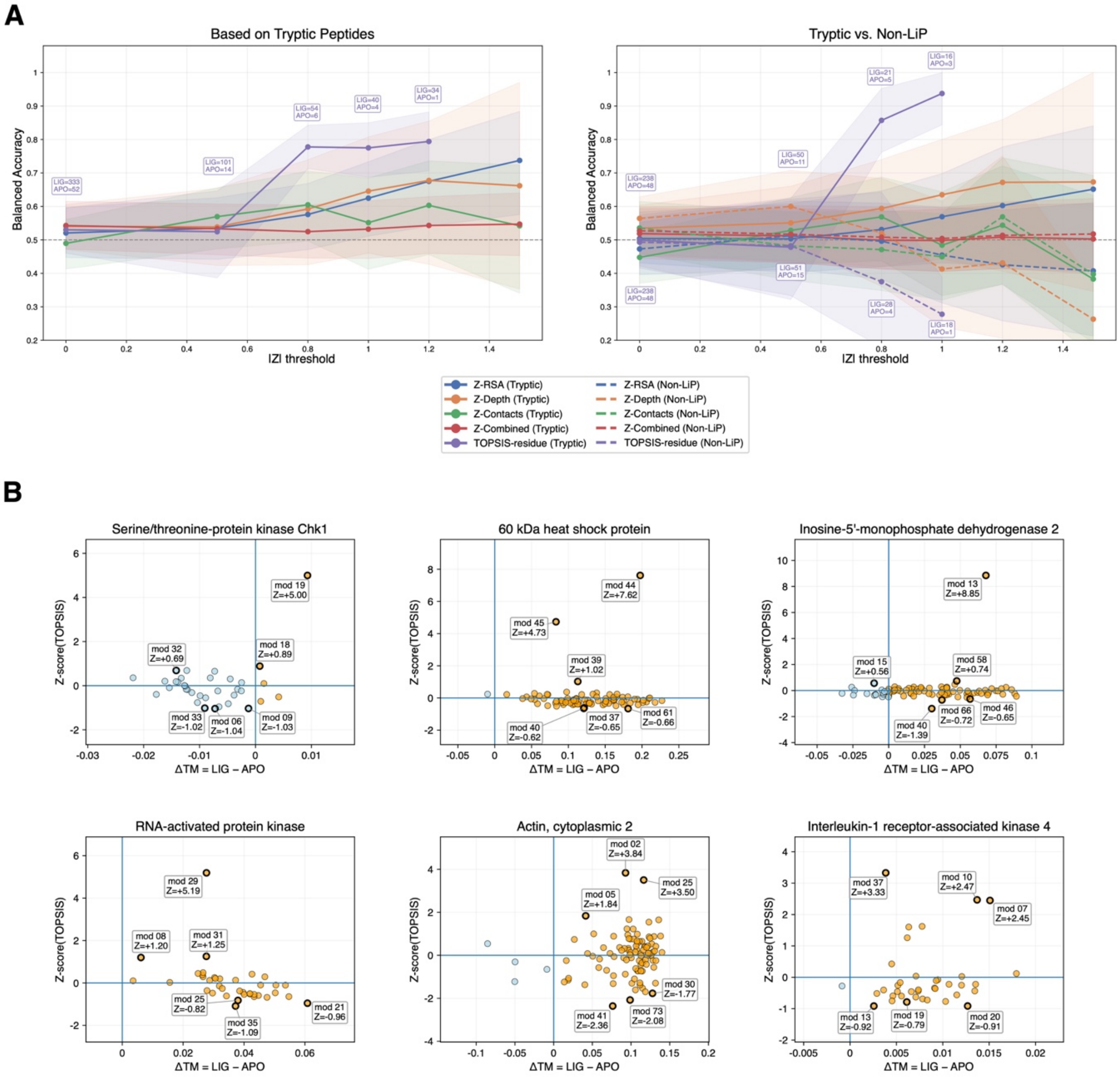


**Supplementary Figure S9. Ranking of BioEmu-generated conformations using structural signatures derived from an independent ATP LiP-MS dataset.**

A) Balanced accuracy as a function of increasing absolute Z-score thresholds ($|Z|$) for five scoring strategies: individual structural descriptors (Z-RSA, Z-Depth and Z-Contacts), their linear combination (Z-Combined = −ZRSA + ZDepth + ZContacts), and residue-level TOPSIS integrating all three descriptors (TOPSIS-residue). The left panel shows classification performance based on fully tryptic LiP-responsive regions across all six proteins. The right panel compares classification performance based on fully tryptic LiP-responsive regions (solid lines) and non-LiP regions (dashed lines), restricting the analysis to the five proteins represented in both groups.

Conformational assignments were evaluated against the relative global structural similarity of the generated models to the experimentally determined ligand-bound and reference structures, as described in Figure 5. Balanced accuracy was calculated as the average of the classification accuracies for ligand-like and reference-like models, thereby accounting for the unequal representation of the two conformational classes. Shaded areas indicate 95% confidence intervals obtained by stratified bootstrap resampling (2,000 iterations, with separate resampling within the ligand-like and reference-like classes; see Methods). The numbers of ligand-like (LIG) and reference-like (APO) models retained at each threshold are indicated for TOPSIS. Dashed horizontal lines indicate the random classification baseline (balanced accuracy = 0.5).

B) Agreement between standardized TOPSIS scores derived from fully tryptic LiP-responsive regions and relative global structural similarity to the two experimental conformations (ΔTM = TM_LIG − TM_APO) for each of the six proteins. Each circle represents an individual BioEmu-generated conformation. Orange and light blue circles indicate models with greater global structural similarity to the ligand-bound and reference structures, respectively. Positive TOPSIS Z-scores indicate greater consistency with the ligand-associated structural signature relative to other models in the same ensemble, whereas negative values indicate lower consistency with this signature. ΔTM reflects relative structural similarity to the two experimental conformations rather than absolute structural agreement with either conformation. Horizontal and vertical lines indicate $Z = 0$ and $\Delta TM = 0$, respectively. Selected models are annotated with their identifiers and TOPSIS Z-scores.

The analysis was performed using the independent eight-point ATP LiP-MS dataset and the original staurosporine dataset.

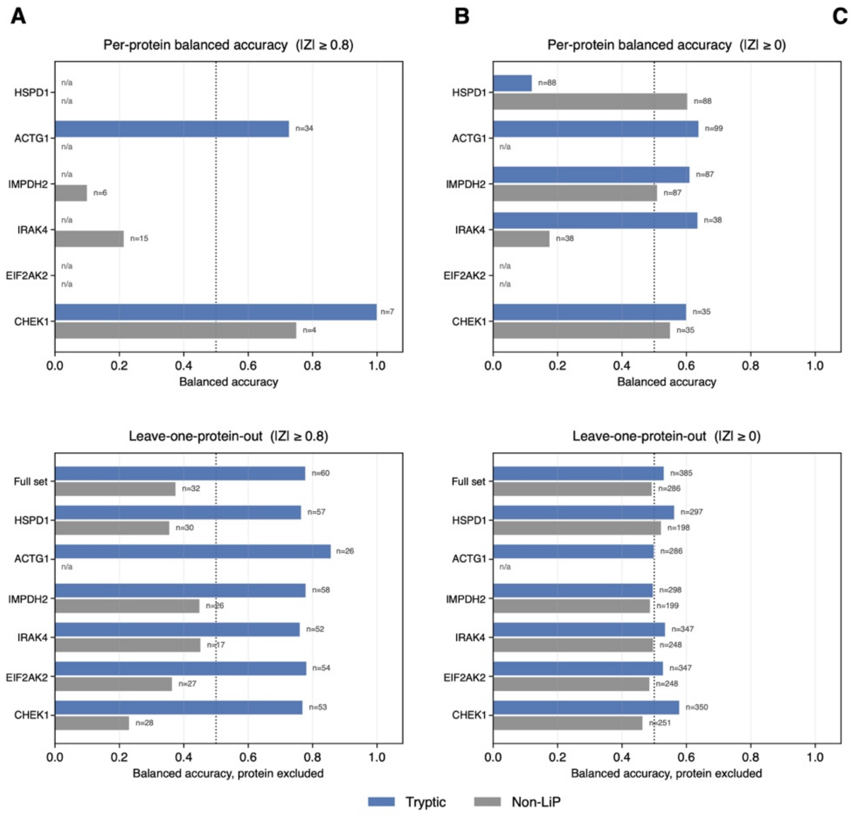


**C**

Tryptic

| $\lvert Z \rvert$ | n | Balanced accuracy | p (global) | p (single protein) |
| --- | --- | --- | --- | --- |
| 0 | 385 | 0.530 | 0.243 | 0.050 |
| 0.5 | 115 | 0.524 | 0.482 | 0.518 |
| **0.8** | **60** | **0.778** | **0.015** | **0.020** |
| 1 | 44 | 0.775 | 0.061 | 0.188 |
| 1.2 | 35 | 0.794 | 0.437 | 0.641 |
| 1.5 | 22 | n/a | n/a | n/a |

Non-LiP

| $\lvert Z \rvert$ | n | Balanced accuracy | p (global) | p (single protein) |
| --- | --- | --- | --- | --- |
| 0 | 286 | 0.493 | 0.638 | 0.539 |
| 0.5 | 66 | 0.482 | 0.715 | 0.749 |
| 0.8 | 32 | 0.375 | 0.936 | 0.913 |
| 1 | 19 | 0.278 | 1.000 | 1.000 |
| 1.2 | 13 | n/a | n/a | n/a |
| 1.5 | 10 | n/a | n/a | n/a |

**Supplementary Figure S10. Protein-level evaluation and sensitivity analysis of TOPSIS-based conformational state classification using an independent ATP LiP-MS dataset.**

A) Individual protein-level balanced accuracy (upper panel) and leave-one-protein-out sensitivity analysis (lower panel) for models retained at a Z-score threshold of $|Z| \geq 0.8$.

B) Corresponding analyses performed without Z-score filtering ($|Z| \geq 0$).

For the leave-one-protein-out analysis, pooled balanced accuracy was recalculated after sequential exclusion of all models belonging to each individual protein. Results obtained using residues covered by fully tryptic LiP-responsive peptides and non-LiP peptides are shown in blue and grey, respectively. The number of models included in each analysis (n) is indicated alongside the corresponding bar. Balanced accuracy was undefined when only one conformational class was represented among the retained models (n/a). Dotted vertical lines indicate the random classification baseline (balanced accuracy = 0.5).

C) Balanced accuracy, number of retained models (n) and corresponding permutation p-values across increasing absolute Z-score thresholds for TOPSIS rankings based on fully tryptic LiP-responsive and non-LiP regions. Statistical significance was assessed using one-sided permutation tests with 10,000 label permutations, either across all models irrespective of protein identity [p (global)] or independently within each protein [p (single protein)]. In the latter case, conformational labels were shuffled separately within each protein to preserve protein-specific class balance, and pooled balanced accuracy was recalculated across all retained models. Thus, p (single protein) refers to the within-protein permutation procedure rather than to statistical significance assessed for individual proteins. Reported p-values are nominal and were not adjusted for multiple testing.

The analysis was performed using the independent eight-point ATP LiP-MS dataset and the original staurosporine dataset.
